# Replacing the Native Chitin-Binding Domain of *Metarhizium anisopliae* Chi2 Chitinase with a *Bombyx mori*-Derived Domain Enhances Insect Cuticle Binding of the Chimeric Enzyme cChi2 In Vitro

**DOI:** 10.64898/2026.12.14.772528

**Authors:** Neha Maurya, Gurvinder Kaur Saini

## Abstract

*Metarhizium anisopliae* is an effective entomopathogenic fungus for biological control of insect pests, but its slow killing speed limits practical use. Because the insect cuticle is rich in chitin, the ability of the chitinase Chi2 to bind insoluble chitin is likely an important determinant of its performance during infection. Chitin-binding domains (ChBDs) mediate chitinase binding to insoluble chitin, and earlier studies have added ChBDs to chitinases that naturally lack one; however, to our knowledge, replacing the native ChBD of an entomopathogenic fungal chitinase with an insect-derived ChBD has not been examined. Here, the native ChBD (CBM1) of *M. anisopliae* Chi2 was replaced with the *Bombyx mori* chitn-binding domain (BmChBD, CBM14 family) to generate the chimeric chitinase cChi2. Chi2 and cChi2 were expressed in *Escherichia coli* BL21(DE3), purified by Ni-NTA affinity chromatography, and compared using *Samia ricini* cuticle powder as an insoluble chitin-containing substrate. cChi2 showed 30.87% higher cuticle binding than Chi2 (10.81 ± 1.8 vs. 8.26 ± 2.1 µg/mg cuticle powder; *p* = 0.041, paired t-test), whereas specific chitinase activity on cuticle powder was not significant (0.61 ± 0.052 vs. 0.41 ± 0.07 U/mg protein; *p* = 0.109, paired t-test). Values are mean ± SEM (n = 3). Replacing the native ChBD with an insect-derived ChBD can thus enhance binding of a fungal chitinase to insect cuticle in vitro; whether this improves cuticle degradation and virulence remains to be tested in bioassays.

## 1. Introduction

Chemical pesticides are widely used for the control of insect pests. However, their use poses hazards to the environment, as well as to non-target organisms and human health (1–3). Therefore, safer, environmentally friendly and sustainable substitutes are required (4–6). *Metarhizium anisopliae, an* entomopathogenic fungus, is effective against various arthropod pests and disease vectors, including termites (7), ticks (8, 9), mosquitoes (10), and crop-damaging insects (11). However, its relatively slow speed of killing allows infected insect hosts to continue feeding and damaging crops for several days after fungal application (12).

Infection by *M. anisopliae* begins with conidial adhesion to the insect epicuticle, followed by germination, appressorium formation, and penetration of the cuticle through enzymatic degradation and mechanical pressure (13, 14). The insect cuticle serves as the primary physical barrier against fungal invasion, with the epicuticle forming its outermost layer (13–16). Cuticle penetration is facilitated by the coordinated secretion of hydrolytic enzymes, including lipases, proteases, and chitinases, where lipases degrade epicuticular lipids, proteases, and chitinases degrade the protein and chitin components of the procuticle (13, 14). Among these, *M. anisopliae* produces the subtilisin-like protease Pr1A (12) and the chitinase Chi2 (17), both of which are virulence-associated enzymes. Because the insect cuticle contains abundant chitin, the ability of Chi2 to recognize and bind efficiently to insoluble chitin is likely to be an important determinant of its functional performance. Enhancing the cuticle-degrading efficiency of such enzymes may therefore help to accelerate host infection and reduce the time to kill (12, 17).

Chitinases (EC 3.2.1.14) are classified into two major glycoside hydrolase (GH) families, GH18 and GH19, based on their amino acid sequence and structural characteristics (18). Most fungal chitinases belong to the GH18 family and are further classified into three subgroups, A, B, and C, based on sequence similarities and differences in their structural and catalytic properties (18). Subgroup B chitinases are associated with nutritional and host-interaction functions and frequently possess a C-terminal carbohydrate-binding module (CBM), although the CBM family varies among fungal species (18). In *M. anisopliae*, Chi2 is a GH18 subgroup B chitinase that possesses a C-terminal CBM1, a chitin-binding module (chitin-binding domain, ChBD) (19, 20). Chitin-binding domains (ChBDs), which are CBMs specialized for binding chitin, play an important role in facilitating the interaction of GH18 chitinases with insoluble chitin substrates (21). These domains enable the chitinase to interact and closely associate with insoluble chitin, increasing enzyme–substrate proximity and potentially enhancing chitin degradation without necessarily affecting activity toward soluble substrates (21–24). Therefore, ChBDs represent promising targets for engineering chitinases to modify their interactions with insoluble chitin substrates.

Earlier studies have shown that ChBD engineering can alter the substrate-binding properties of chitinases. For instance, chimeric chitinases constructed by exchanging ChBDs between *Bacillus thuringiensis* and *Bacillus licheniformis* showed higher binding affinity toward colloidal and crystalline chitin compared with their respective wild-type enzymes (25). In another study, ChBDs derived from plant, bacterial, and insect sources were fused to the ChBD-lacking chitinase *Bbchit1* of the entomopathogenic fungus *Beauveria bassiana*. Among the resulting chimeric enzymes, the construct containing the *Bombyx mori* chitin-binding domain (BmChBD) exhibited the highest chitin-binding and chitinolytic activities and was also associated with enhanced fungal virulence against insects (26). Together, these findings suggest that ChBD engineering, through either domain exchange or addition, could improve the performance of chitinases on insoluble chitin substrates.

In contrast to the previously described *Bbchit1* chimera which was constructed by fusing BmChBD to a *Bbchit1* fungal chitinase that does not naturally contain a ChBD (26), in the present study, the endogenous ChBD of *M. anisopliae chi2* (20) was replaced with BmChBD, generating a chimeric chitinase *cchi2*. Whereas the native *chi2* contains a CBM1, BmChBD is a ChtBD2-type domain belonging to the CBM14 family (26, 27). Because CBM14 domains are naturally associated with chitin-rich insect structures (27, 28), BmChBD is a rational candidate for testing whether an insect-derived ChBD alters Chi2 interaction with insoluble chitin. To our knowledge, the effect of replacing the native chitin-binding module of an entomopathogenic fungal chitinase with an insect-derived ChBD has not been examined.

We hypothesized that ChBD swapping could alter and potentially enhance Chi2 association with insoluble chitin and its apparent chitinolytic activity. The objective of this study was to evaluate the effects of replacing the native ChBD with BmChBD on the chitin-binding and chitinolytic activities of Chi2. Wild-type *chi2* and *cchi2* were cloned, expressed, and purified, and their chitin-binding and chitinolytic activities were compared using *Samia ricini* cuticle powder as an insoluble chitin-containing substrate. This approach may provide a basis for future investigations into the effects of ChBD replacement on cuticle degradation and fungal virulence *in vivo*.

## 2. Material and methods

### 2.1 Bacterial strains, reagents and kits

*E. coli* TOP10 was used for cloning and plasmid maintenance, and pET-28a(+) was used as the expression vector. *E. coli* BL21(DE3) competent cells, restriction enzymes (NcoI and XhoI), T5 exonuclease and Taq DNA ligase were purchased from New England Biolabs (NEB), USA. Phusion High-Fidelity DNA polymerase was obtained from Thermo Fisher Scientific, USA. Oligonucleotide primers for amplification of *chi2* and *cchi2* were synthesized by GCC Biotech (I) Pvt. Ltd., India. Gel extraction and PCR clean-up were performed using the NucleoSpin Gel and PCR Clean-up kit (Macherey-Nagel GmbH, Germany). Ni-NTA resin, Tris base, Bradford reagent, kanamycin, IPTG, Coomassie Brilliant Blue R-250, Luria-Bertani medium, EDTA, sodium hydroxide (NaOH), sodium chloride (NaCl), imidazole, copper sulfate (CuSO₄·5H₂O), sodium carbonate (Na₂CO₃), monobasic potassium phosphate (KH₂PO₄) and dibasic potassium phosphate (K₂HPO₄) were procured from HiMedia, India. Sodium dodecyl sulfate (SDS), DNSA (3,5-Dinitrosalicylic Acid reagent), Folin-Ciocalteu reagent and glycerol were obtained from SRL, India. Bovine serum albumin (BSA) and sodium potassium tartrate were purchased from Sigma-Aldrich, USA. DNA and protein ladders were purchased from Thermo Fisher Scientific, India, and Bio-Rad, India, respectively.

#### Gibson assembly master mix

The Gibson assembly master mix was prepared in-lab using the required enzymes and reaction components. The 5× isothermal reaction mix contained 25% (w/v) PEG-8000, 500 mM Tris-HCl (pH 7.5), 50 mM MgCl₂, 50 mM DTT, 1 mM of each of the four dNTPs and 5 mM NAD. Briefly, 120 µL of master mix was prepared by combining 30.8 µL of 5× isothermal reaction mix, 0.4 µL of T5 exonuclease (10 U/µL), 1.2 µL of Phusion High-Fidelity DNA polymerase (2 U/µL), 1.6 µL of Taq DNA ligase (40 U/µL) and 86.0 µL of nuclease-free water (Table S1). The master mix was stored in aliquots at −20 °C.

### 2.2 Cloning of wild-type *chi2* and chimeric *cchi2* genes

#### 2.2(a) Amplification of *chi2* gene

The DNA sequence of *chi2 gene* from *M. anisopliae var. anisopliae* strain E6 (GenBank accession no. DQ011663.2) was used for the primer designing. The forward primer FP-1 excluded the 54-bp sequence encoding the N-terminal 18-amino-acid signal peptide, incorporating an NcoI restriction site. The reverse primer RP-3 had a C-terminal 6×His-tag, a stop codon, and an XhoI restriction site to allow affinity purification. At exon junctions, complementary overlapping sequences were added to the primers: RP-1 and FP-2 contained a 46-bp complementary overlap, and RP-2 and FP-3 contained a 31-bp complementary overlap. The primer sequences are provided in Table S2.

Genomic DNA was extracted from mycelia of *M. anisopliae* strain MTCC 892 using a CTAB-based protocol and used as the template for PCR amplification. The three exons of *chi2* were individually amplified using exon-specific primers (reaction compositions and cycling conditions in Tables S3–S6. PCR products were resolved on 1% agarose gels and purified using a NucleoSpin Gel and PCR Clean-up kit (Macherey-Nagel, Germany). The three purified exon fragments were fused by overlap-extension PCR to generate the intron-free *chi2* coding sequence. PCR reaction composition, and thermal cycling conditions are provided in Tables S7 and S8. The product was gel-purified and cloned into NcoI/XhoI-digested, purified pET-28a(+) by Gibson Assembly (50°C, 60 min). The cloned construct was verified by restriction digestion, colony PCR, and Sanger sequencing, and confirmed to match the reference sequence.

#### 2.2(b) Amplification of *Bombyx mori* chitin-binding domain with *chi2* overhang

The nucleotide sequence of *B. mori* chitinase (GenBank accession: AF273695.1) was retrieved from the NCBI database, and the region encoding the chitin-binding domain (ChBD; nt 1495– 1638) was selected for amplification. The ChBD was amplified by PCR with Phusion DNA polymerase, using a *B. mori* chitinase cDNA clone (fepM03A03) as template and gene-specific primers designed to add a sequence complementary to the *chi2* gene at the 5′ end of the amplicon. The resulting fragment, designated *Bmchi2*, thus comprises the *B. mor*i ChBD flanked at its 5′ end by a *chi2*-complementary overhang, enabling its subsequent fusion with *chi2* by Gibson assembly. Primer sequences are given in Table S2. PCR reaction composition, and thermal cycling conditions are given in Tables S9 and S10 respectively. The amplified product was analysed by 1% agarose gel electrophoresis and purified using the NucleoSpin Gel and PCR Clean-up kit.

### 2.3 Construction and cloning of chimeric *cchi2* gene

To replace the native chitin-binding domain of *chi2* gene with BmChBD, *chi2* was reamplified using the original forward primer and a new reverse primer carrying a 3′ BmChBD overhang. PCR reaction composition and thermal cycling conditions are provided in Tables S11 and S12. The *chi2Bm and Bmchi2* fragments, which overlap at the *chi2*–BmChBD junction, were fused by Gibson assembly using the master mix to generate the chimeric *cchi2* gene. PCR products were resolved on 1% agarose gels and purified using the NucleoSpin Gel and PCR Clean-up kit. pET-28a(+) was digested with *Nco*I and *Xho*I (NEB), gel purified, and ligated with *cchi2* by Gibson assembly (vector:insert molar ratio 1:3; 10 µL reaction; 50 °C, 60 min) method. The products were transformed into *E. coli* TOP10 and selected on LB agar containing kanamycin (50 µg/mL). Positive *chi2* and *cchi2* clones were confirmed by colony PCR, restriction digestion and DNA sequencing.

### 2.4 Chi2 and cChi2 protein expression

Single colonies of *E. coli* BL21(DE3) containing pET-28a-*chi2* or pET-28a-*cchi2* were inoculated separately into 5 mL of Luria-Bertani (LB) broth containing kanamycin (50 µg/mL), and cultures were incubated overnight at 37 °C with shaking at 200 rpm. Overnight cultures (1% v/v) were inoculated into 500 mL of fresh LB medium containing kanamycin (50 µg/mL) and grown at 37 °C with shaking until OD₆₀₀ reached 0.6. Protein expression was induced with 0.5 mM isopropyl β-D-1-thiogalactopyranoside (IPTG) and cultures were incubated at 16 °C for 16 h.

### 2.5 Chi2 and cChi2 protein affinity purification

Following induction, cells were harvested by centrifugation at 10,000 rpm for 30 min at 4°C and resuspended in binding/lysis buffer A (40 mM Tris-HCl, 400 mM NaCl, 10 mM imidazole, 10% glycerol). Cells were lysed by sonication using a Vibra-Cell sonicator with 4 s ON/20 s OFF pulses, and the lysate was centrifuged at 13,000 rpm for 1 h at 4 °C. The clarified supernatant was loaded onto a nickel-nitrilotriacetic acid (Ni-NTA) affinity chromatography column pre-equilibrated with binding buffer A. Bound proteins were eluted with elution buffer (binding buffer A containing 400 mM imidazole), and the eluted fractions were analyzed by 15% sodium dodecyl sulfate-polyacrylamide gel electrophoresis (SDS-PAGE). Gels were imaged using a Gel Doc EZ gel documentation system and analyzed with Image Lab software v4.0 (Bio-Rad, USA).

### 2.6 Quantification of protein

Concentrations of the purified recombinant proteins were determined by the Bradford method measuring absorbance at 595 nm. Bovine serum albumin (BSA; Sigma-Aldrich, USA) was used to prepare a standard curve in the range of 10–100 µg mL⁻¹, and protein concentrations were determined from the curve.

### 2.7 Cuticle preparation

Fourth-instar larvae of the Eri silkworm (*Samia ricini*) were obtained from a silkworm producer in Guwahati, India, and stored at −20 °C overnight. The following day, the larvae were gently squeezed by hand to expel the visceral organs. The cuticles thus obtained were washed thoroughly under tap water followed by distilled water, dried in an oven for 5 h, and ground to a coarse powder.

### 2.8 Comparative binding assay

Binding assays were performed in 1.5 mL microcentrifuge tubes containing 5 mg of cuticle powder in 1 mL of 50 mM potassium phosphate buffer (pH 7.0). Chi2 or cChi2 (2 µL; 100 µg) was added to separate reactions, and the mixtures were incubated on ice for 4 min. The cuticle was then separated from the supernatant by centrifugation at 10,000 rpm for 5 min. The amount of unbound enzyme in the supernatant was determined by the Lowry method. The amount of cuticle-bound enzyme was calculated as the difference between the initial enzyme amount (100 µg) and the unbound enzyme.

### 2.9 Comparative chitinase assay

Chitinase activity was measured using 1% (w/v) Eri silkworm cuticle powder as the substrate in 50 mM potassium phosphate buffer (pH 7.0). Reaction mixtures consisting of 495 µL of substrate and 5 µL (250 µg) of Chi2 or cChi2 were prepared in separate tubes and incubated at 28°C for 4 min. The reaction was terminated by addition of 500 µL DNS reagent and boiling for 10 min. After centrifugation, the absorbance of the supernatant was measured at 540 nm and the amount of reducing sugar released was calculated from a N-acetyl-D-glucosamine (GlcNAc) standard curve. One unit of chitinase activity was defined as the amount of enzyme that releases 1 μg of reducing sugar (as GlcNAc equivalents) per minute under the assay conditions.

### 2.10 Sequence analysis

Multiple sequence alignment of various chitinase sequences was performed using Clustal Omega on the EMBL-EBI web server. A phylogenetic tree was constructed using MEGA11 software

### 2.11 Homology modeling

Three-dimensional structures of Chi2 (excluding its native chitin-binding domain) and BmChBD were predicted by homology modelling using PHYRE2. The two structures were then joined using UCSF Chimaera to generate a full-length model of the chimeric cChi2 protein.

### 2.12 Statistical analysis

All assays were performed in three independent experiments, each in triplicate. Data are presented as mean ± SEM. Differences between Chi2 and cChi2 in the binding and chitinase activity assays were analysed using a paired t-test in Microsoft Excel, and *p* < 0.05 was considered statistically significant.

**Image 1.**
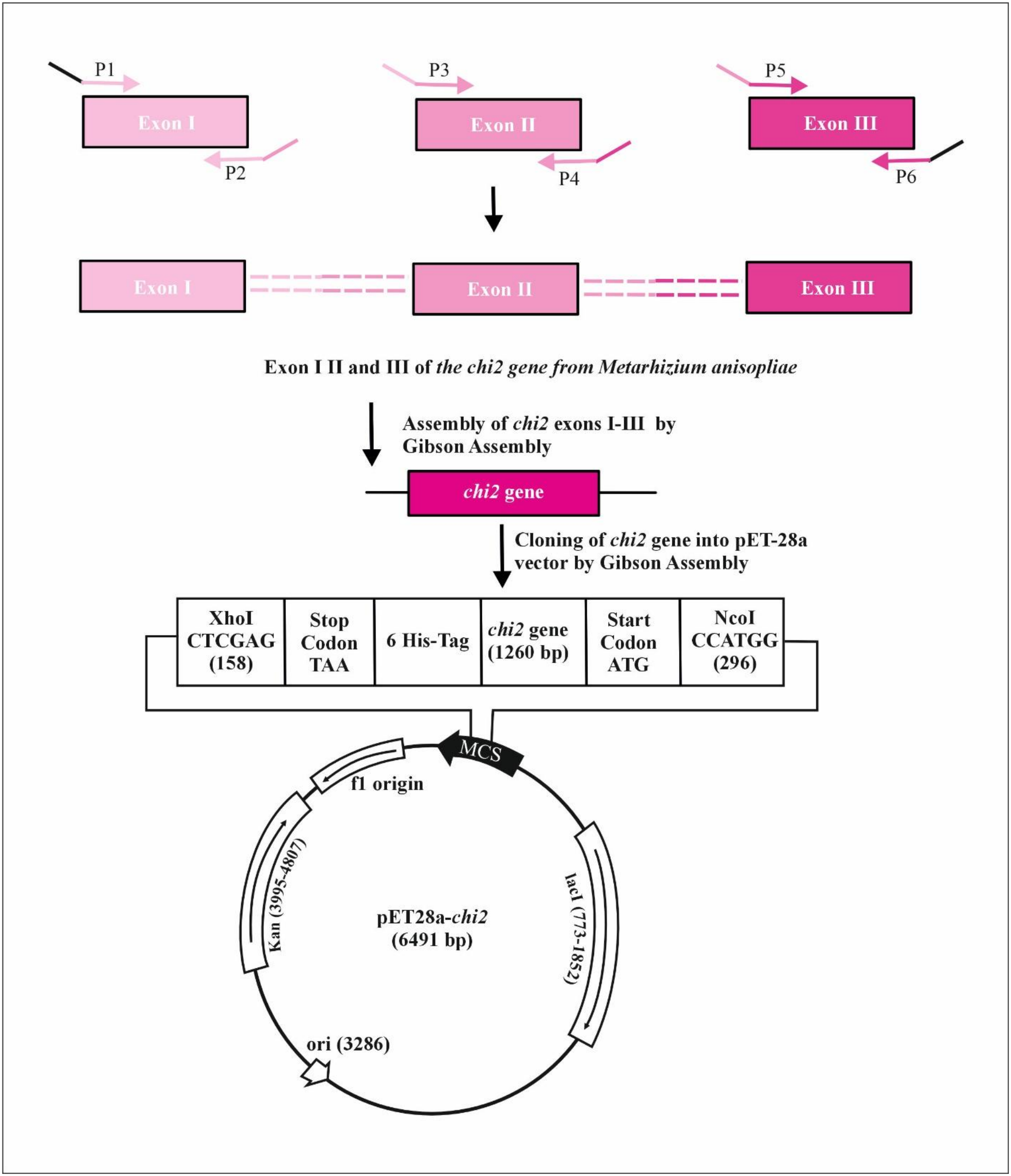
Pictorial representation of the amplification and assembly of the three exons of the chi2 gene from Metarhizium anisopliae. Exons I, II and III were individually amplified using primer pairs P1/P2, P3/P4 and P5/P6, respectively. Overlapping sequences were introduced through primer pairs P2/P3 and P4/P5, as indicated by dashed lines, to facilitate the fusion of adjacent exons by Gibson assembly. The three exons were assembled to generate the full-length chi2 gene (1260 bp), which was subsequently cloned into the pET-28a(+) expression vector.

**Image 2.**
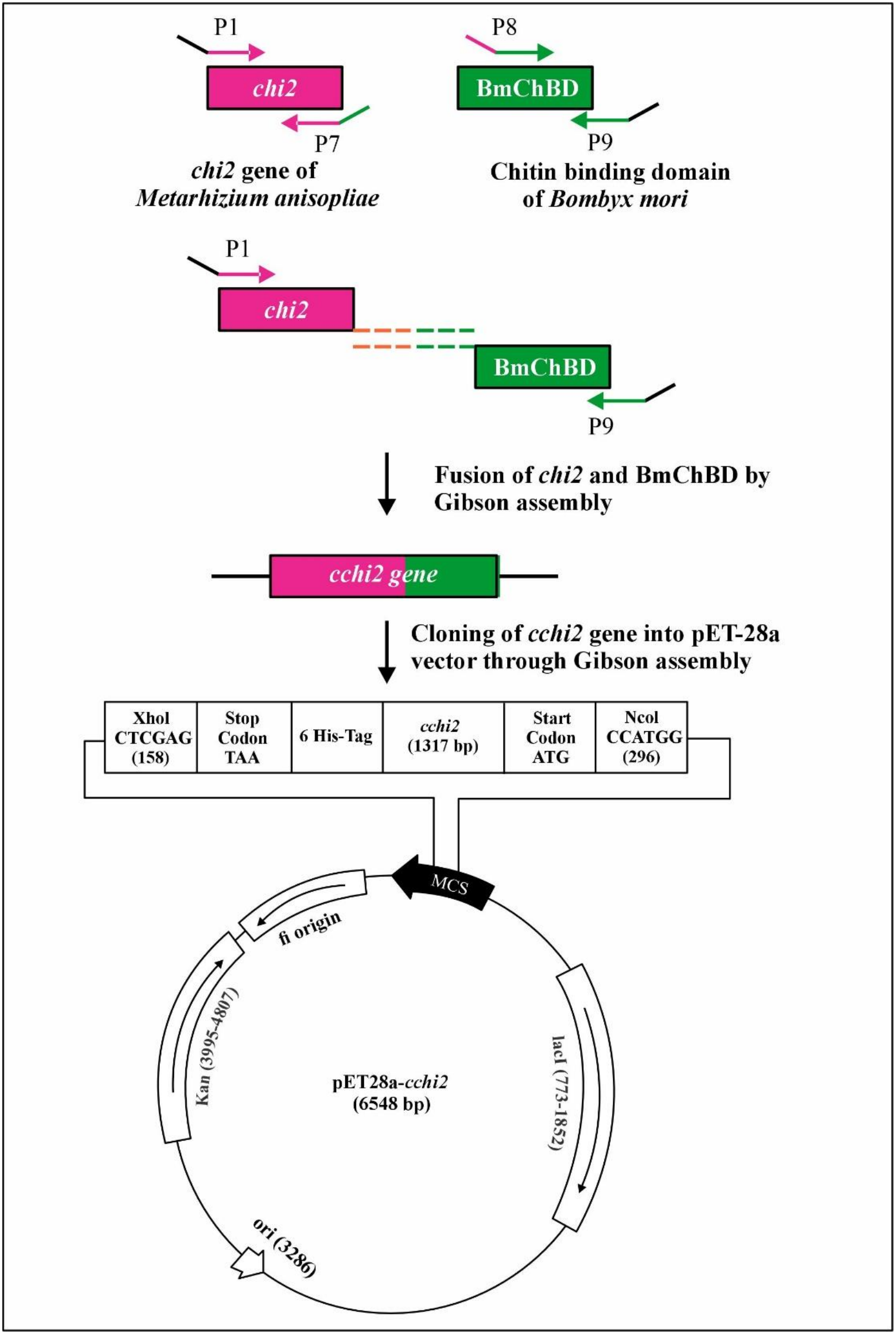
Schematic representation of the construction and cloning of the chimeric cchi2 gene. The chi2 gene from Metarhizium anisopliae and the chitin-binding domain (BmChBD) from Bombyx mori were amplified using primer pairs P1/P7 and P8/P9, respectively. Overlapping sequences (dashed lines) were introduced to facilitate fusion by Gibson assembly. The resulting cchi2 gene (1317 bp) was subsequently cloned into the pET-28a(+) expression vector.

## 3. Results

### 3.1 Amplification of *chi2* gene

The *chi2* gene sequence of *M. anisopliae* was obtained from the NCBI database (GenBank accession no. DQ011663). The three exons of the *chi2* gene were amplified using three sets of exon-specific primers using genomic DNA isolated from the mycelia of *M. anisopliae* as a template. Agarose gel electrophoresis confirmed the successful amplification of exon 1, exon 2 and exon 3, yielding fragments of 251 bp, 961 bp, and 155 bp, respectively (Figs. 1–3). Compatible overhangs were introduced by primers, and the overlap-extension PCR method was employed to fuse the three exons to give the full-length *chi2* gene (1260 bp) (Fig. 4). The exon 1 forward and exon 3 reverse primers introduced NcoI and XhoI sites at the 5′ and 3′ ends, respectively. The PCR-amplified *chi2* gene and NcoI/XhoI-digested pET-28a (+) vector were gel-purified and stored at −20°C for subsequent molecular cloning.

**Fig. 1.**
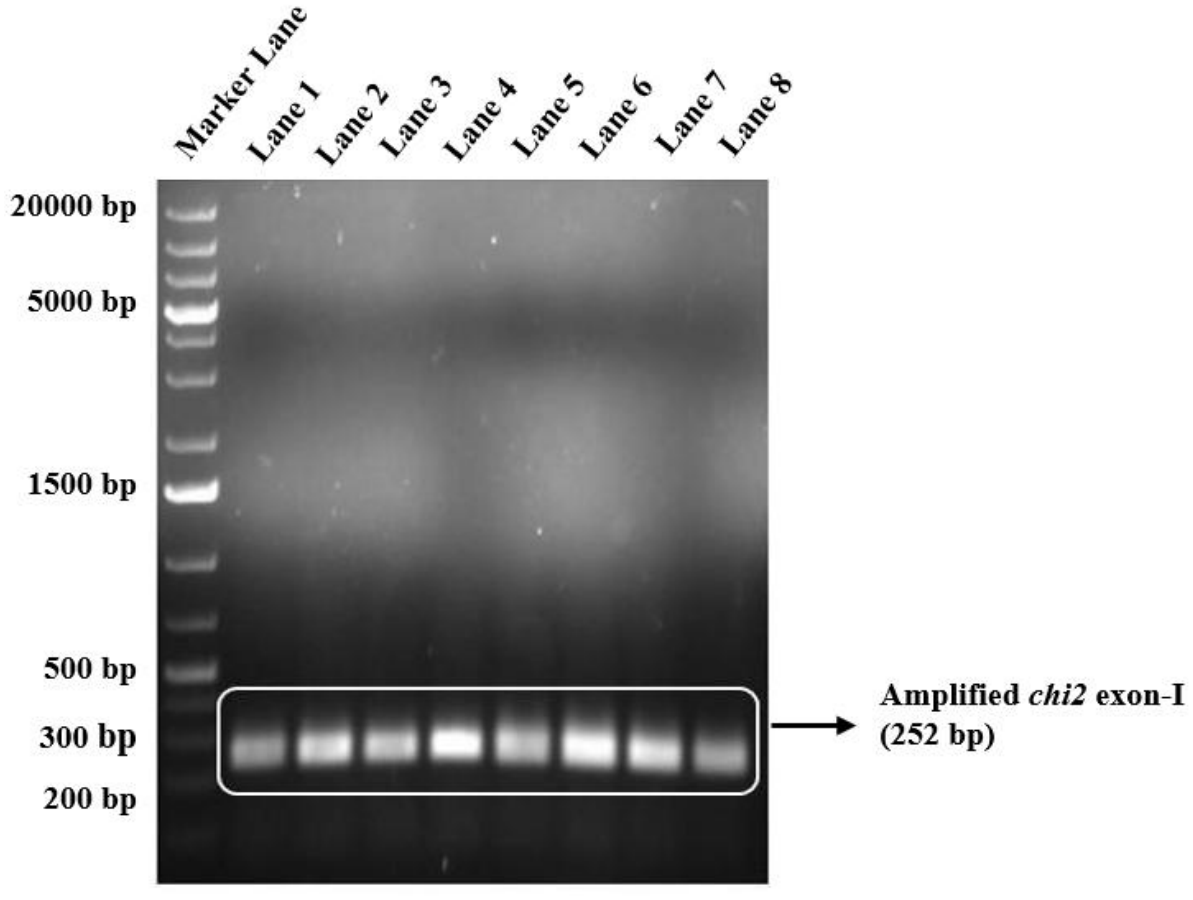
Agarose gel electrophoresis analysis showing PCR amplified exon-1 of *chi2* gene of *Metarhizium anisopliae* using exon-I specific primers. The most intense exon-1 band appeared at 65.2°C. Phusion DNA polymerase was used to amplify the *chi2* exon-I Marker lane – 1 Kb plus DNA Ladder (Thermo Scientific). Lane 1 to 8 – Exon-I of *chi2* gene (252 bp) (Annealing temperature range - 62°C to 69°C).

**Fig. 2.**
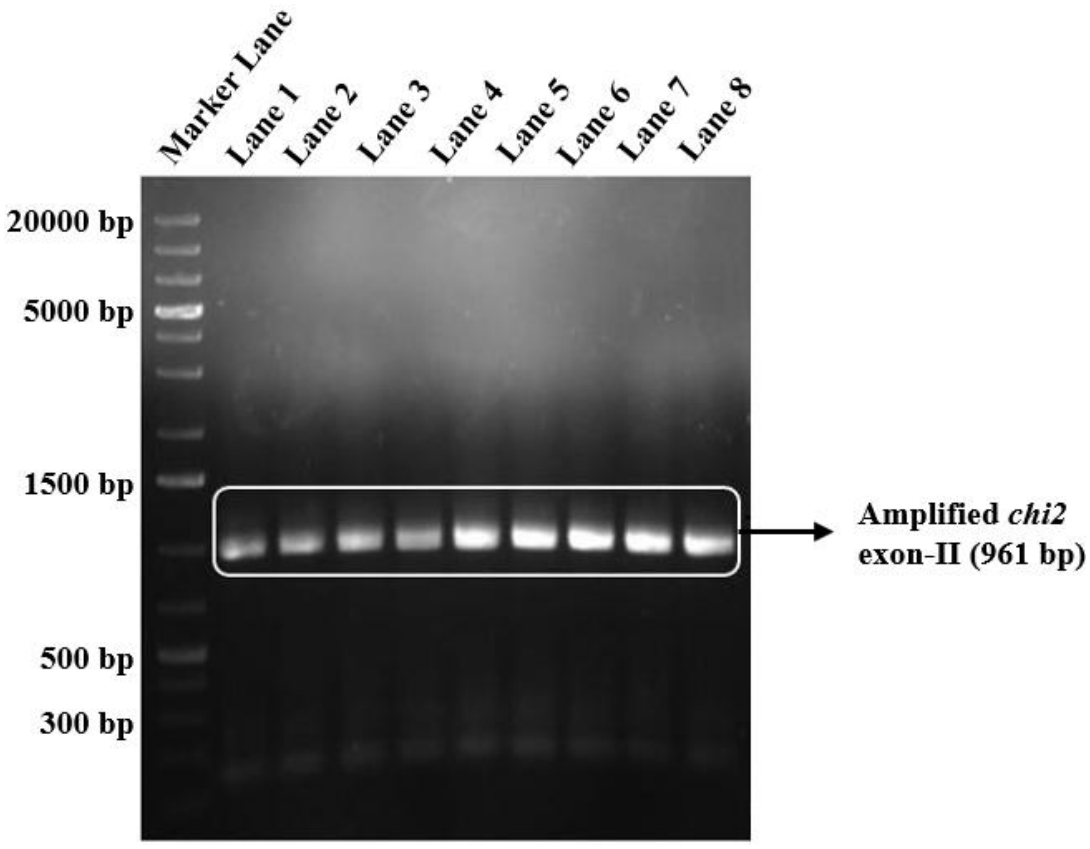
- Agarose gel electrophoresis analysis showing PCR amplified exon-2 of *chi2* gene of *Metarhizium anisopliae* using exon-II specific primers. The most intense band appeared at 67.5°C. Phusion DNA polymerase was used to amplify the *chi2* exon-II Marker lane – 1 Kb plus DNA Ladder (Thermo Scientific). Lane 1 to 9 – Exon-II of *chi2* gene (961 bp) (Annealing temperature range - 62°C to 68.9 °C)

**Fig. 3.**
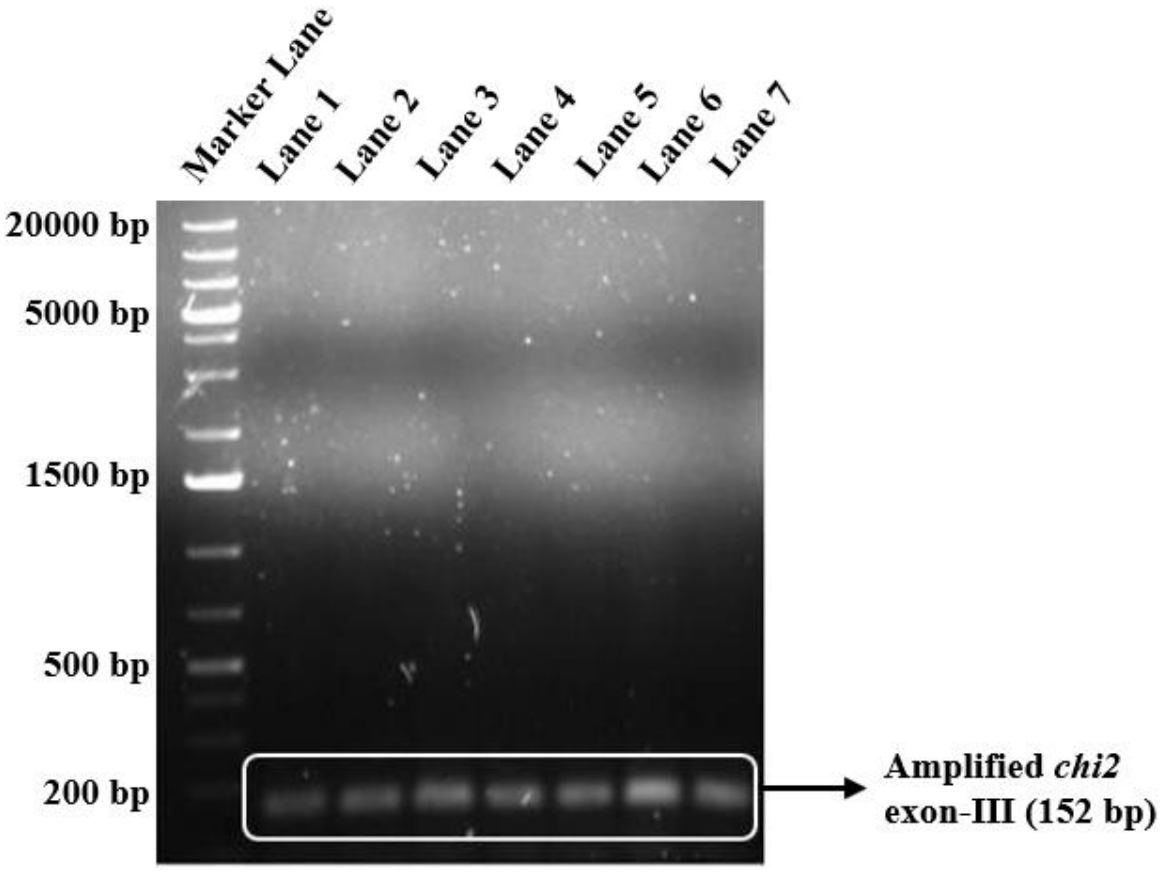
Agarose gel electrophoresis analysis showing PCR amplified exon-III of *chi2* gene of *Metarhizium anisopliae* using exon-specific primers. The most intense Exon-3 band appeared at 70.3°C. Phusion DNA polymerase was used to amplify the *chi2* exon-III Marker lane – 1 Kb plus DNA Ladder (Thermo Scientific). Lane 1 to 8 – Exon-III of *chi2* gene (152 bp) (Annealing temperature range - 65°C to 70.9 °C).

**Fig. 4.**
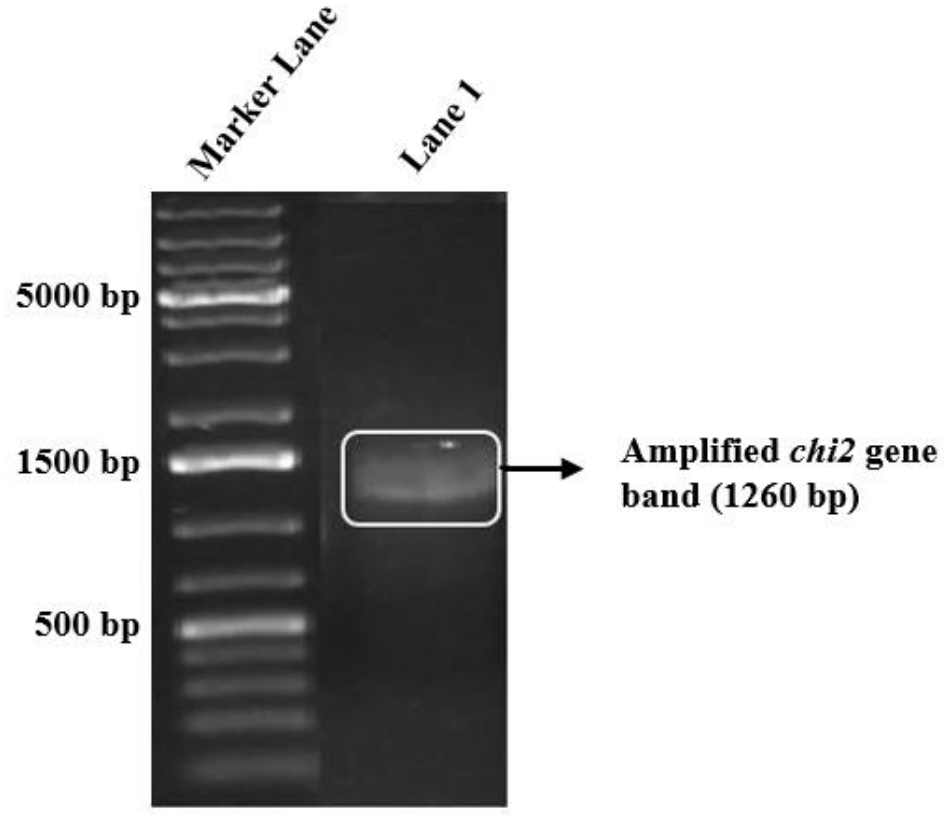
Agarose gel image showing PCR amplified Full *chi2* gene o*f Metarhizium anisopliae* using exon-1 Forward primer and exon-3 Reverse primer. The three exons of the *chi2*gene were fused using the Gibson assembly, and the resulting *chi2* gene DNA-Gibson mixture was used as template to amplify the entire *chi2* gene. Phusion DNA polymerase was used to amplify the *chi2* gene Marker lane – 1 Kb plus DNA Ladder (Thermo Scientific). Lane 1 – *chi2* gene (1260 bp).

### 3.2 Construction and cloning of *cchi2* chimeric chitinase

To generate the *chi2Bm* fragment (without native chitin-binding domain, 1140 bp), the *chi2* gene was reamplified using the old forward primer and a new reverse primer to introduce a BmChBD compatible overlap at the 3′ end. The BmChBD was amplified using fragment-specific primers and *B. mori* chitinase cDNA clone (fepM03A03) as the template, yielding a *Bmchi2* fragment (213 bp) with a *chi2*-compatible overlap at its 5′ end. Agarose gel analysis confirmed the amplification of both fragments (Fig. 5). The *chi2Bm* and *Bmchi2* fragments were gel purified and then fused by Gibson assembly to construct the chimeric *cchi2* gene (Genbank Accession No.-PZ777553). The pET-28a(+) vector was linearized by digestion with NcoI and XhoI. The wild-type *chi2* gene (1260 bp) and the chimeric *cchi2* gene (1317 bp) were then separately assembled into the pET-28a (+) vector (5.3 kbp) linearized vector using Gibson assembly, generating the recombinant plasmids pET-28a-*chi2* (6.63 kbp) and pET-28a-*cchi2* (6.68 kbp), respectively. The recombinant plasmids were transformed into *E. coli* Top10 competent cells, and transformants were selected on LB agar containing 50 µg/mL kanamycin 50 µg/mL at 37°C. The screening of colonies was done by PCR and restriction digestion to identify the positive clones.

**Fig. 5.**
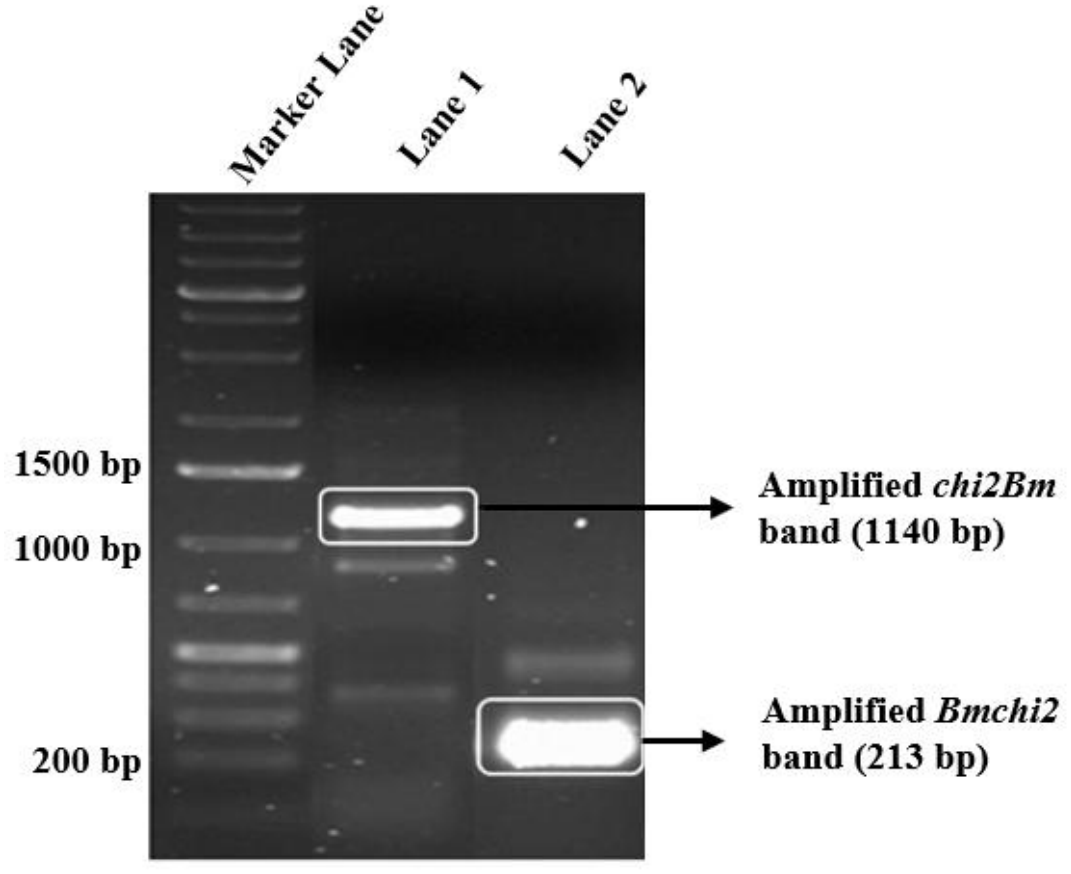
Agarose gel image showing PCR amplified *chi2Bm* (*chi2* gene with BmChBD overhang at 3’end) and *Bmchi2* (BmChBD with *chi2* gene overhang at 5’ end). Phusion DNA polymerase was employed to amplify the *chi2Bm* and *Bmchi2* fragments. Marker lane – 1 Kb plus DNA Ladder (Thermo Scientific). Lane 1– PCR amplified Chi2bm fragment (1140 bp). Lane 2 – PCR amplified Bmchi2 fragment (213 bp).

### 3.3 Isolation and verification of recombinant *chi2* and *cchi2* plasmids

Plasmids were isolated from *chi2* and *cchi2* transformant colonies and visualized on 1% agarose gel. The confirmation of positive clones was done by restriction digestion and PCR. The composition of restriction digestion reactions for *chi2* and *cchi2* plasmids are given in Table S13. The plasmids were digested with NcoI and XhoI restriction enzymes and resolved on 1% agarose gels to verify the presence of insert fragments.

Restriction analysis showed that 2nd and 9th *chi2* plasmids yielded two DNA bands of the pET-28a vector (5231 bp) and *chi2* insert (1260 bp) as expected for the recombinant plasmid (Fig. 6). Similarly, digestion of plasmids isolated from the 2nd to 12th *cchi2* transformant colonies, except the 6th, yielded bands corresponding to the pET-28a vector (5231 bp) and the *cchi2* insert (1317 bp) (Fig. 7). PCR was used as a second confirmation method. PCR amplification using gene-specific primers yielded the expected amplicons from plasmids isolated from the 2nd and 9th chi2 colonies and from the 1st to 12th *cchi2* colonies, except the 7th (Figs. 8 and 9). Selected positive *chi2* and *cchi2* clones were cultured in 5 mL LB medium, and plasmid DNA was isolated and stored at −20 °C for subsequent protein expression studies.

**Fig. 6.**
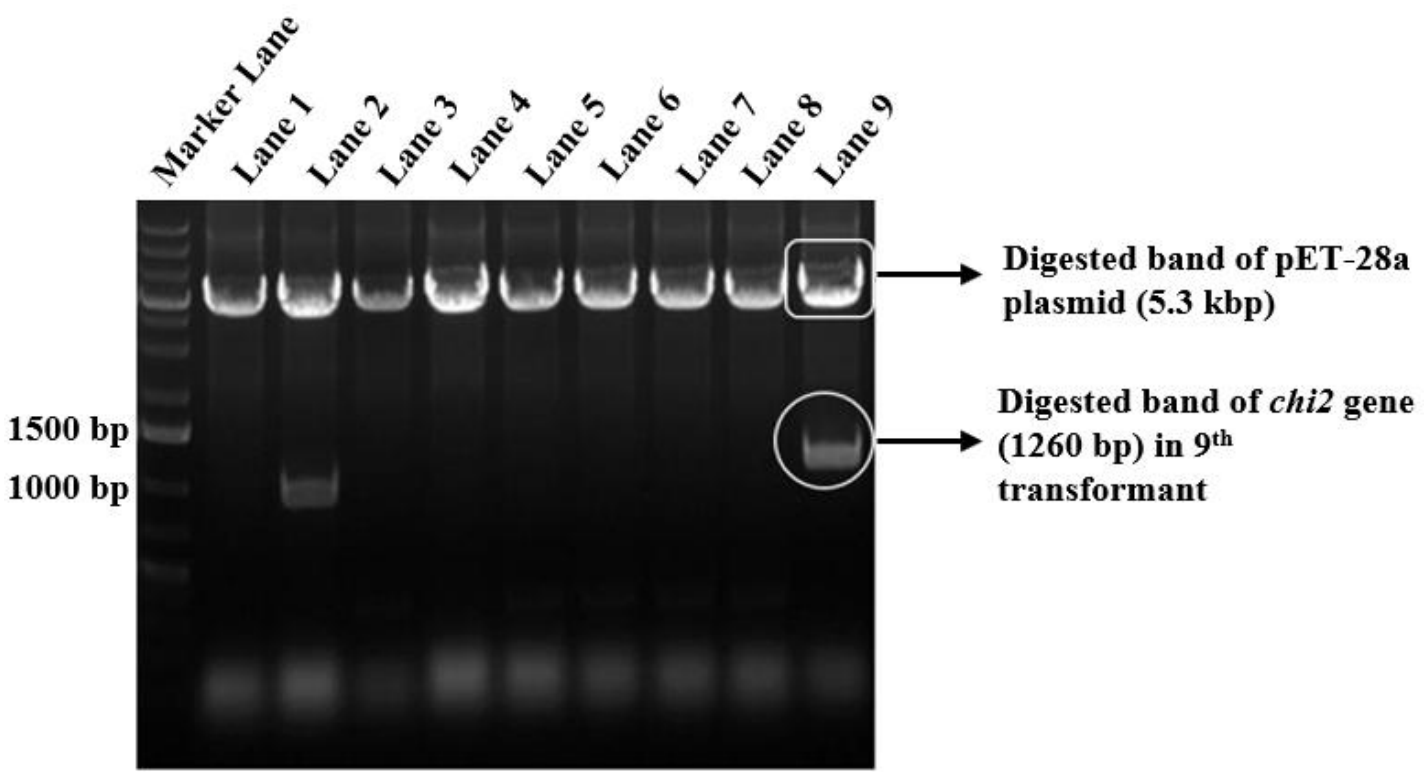
Agarose gel electrophoresis image of chi2 clone confirmation analysis by restriction enzyme digestion. Marker lane – 1 Kb plus DNA Ladder (Thermo Scientific). Plasmids (pET-28a –chi2) isolated from transformants were digested with NcoI and XhoI enzymes. Lane 9 –9th Digested recombinant plasmid showing the chi2 gene insert (1260 bp).

**Fig. 7.**
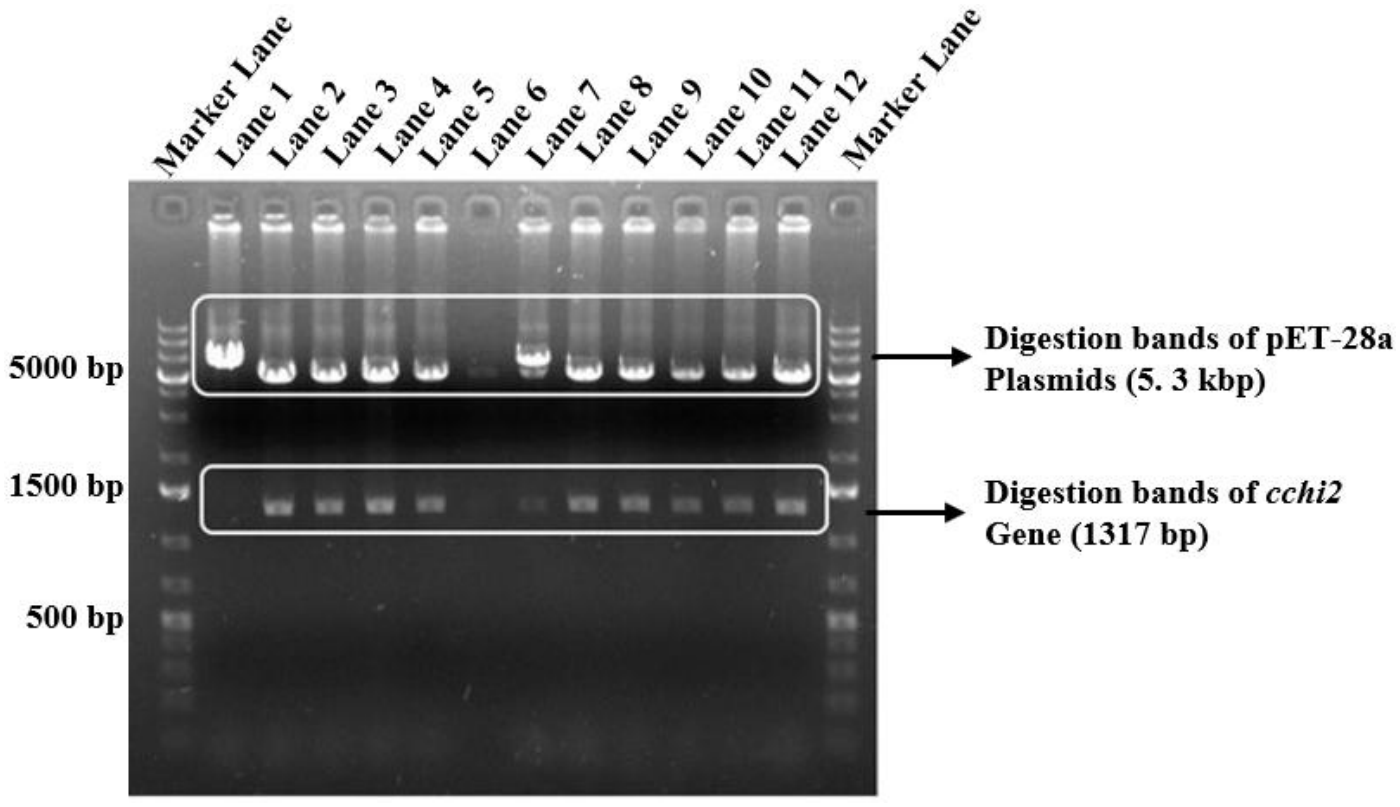
Agarose gel electrophoresis image of *cchi2* clone confirmation analysis by restriction enzyme digestion. Plasmids (pET-28a-*cchi2*) isolated from transformants digested with NcoI and XhoI enzymes. Marker lane – 1 Kb plus DNA Ladder (Thermo Scientific). Lane 1 to 12 – Digested recombinant plasmids (2nd to 5th and 7th to 12th are showing the *cchi2* (1317 bp) gene inserts isolated from transformants digested with NcoI and XhoI enzymes. Marker lane – 1 Kb plus DNA Ladder (Thermo Scientific).

**Fig. 8.**
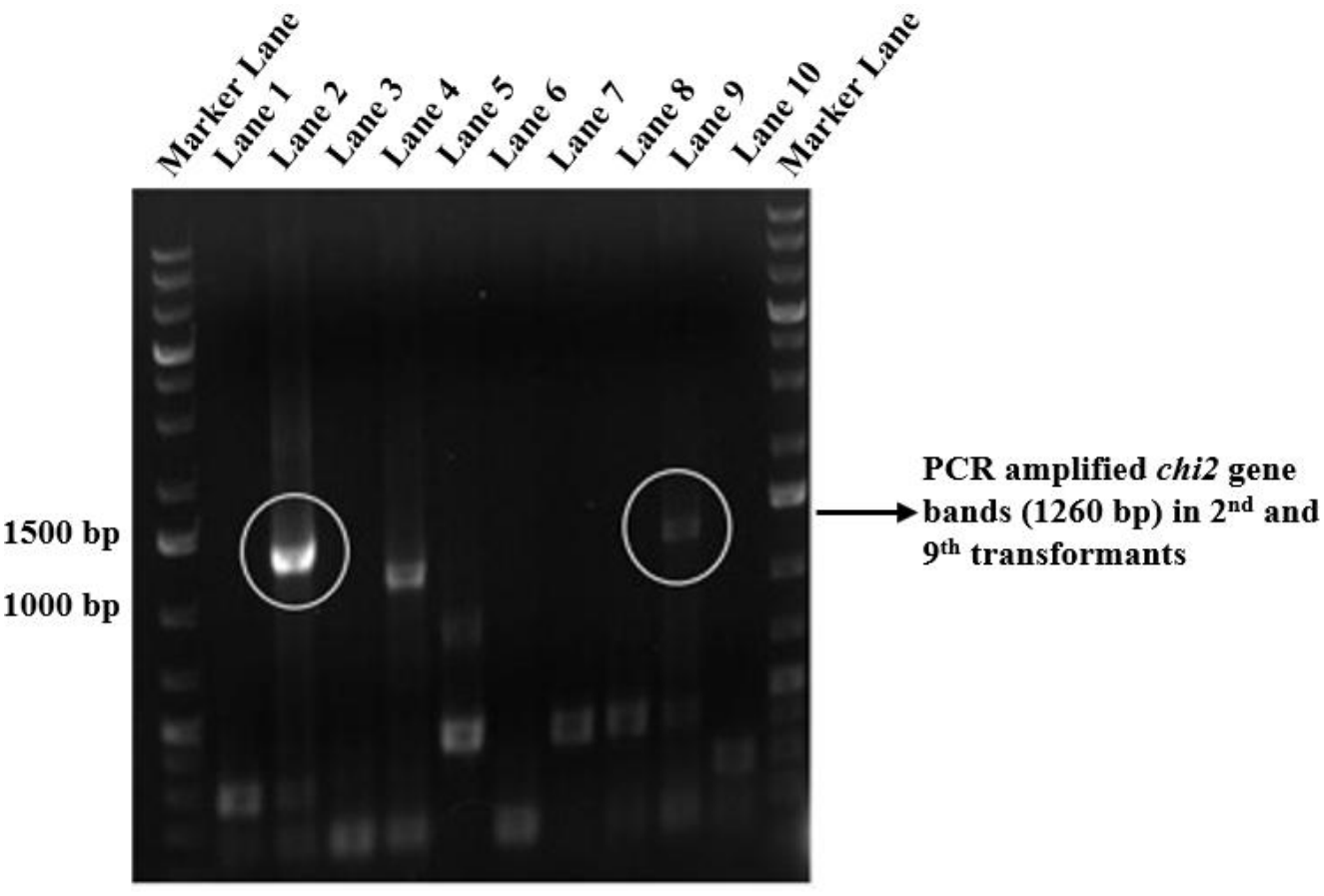
Agarose gel analysis showing PCR amplified *chi2* gene bands from *chi2* clones. PCR confirmation for positive clones was done using Taq DNA polymerase and *chi2* gene-specific primers, using plasmid DNA isolated from *chi2* clone’s 1st to 10th as templates. Marker lane – 1 Kb plus DNA Ladder (Thermo Scientific). Lane 2 and 9 – 2nd and 9th plasmids are showing the *chi2* gene insert (1260 bp).

**Fig. 9.**
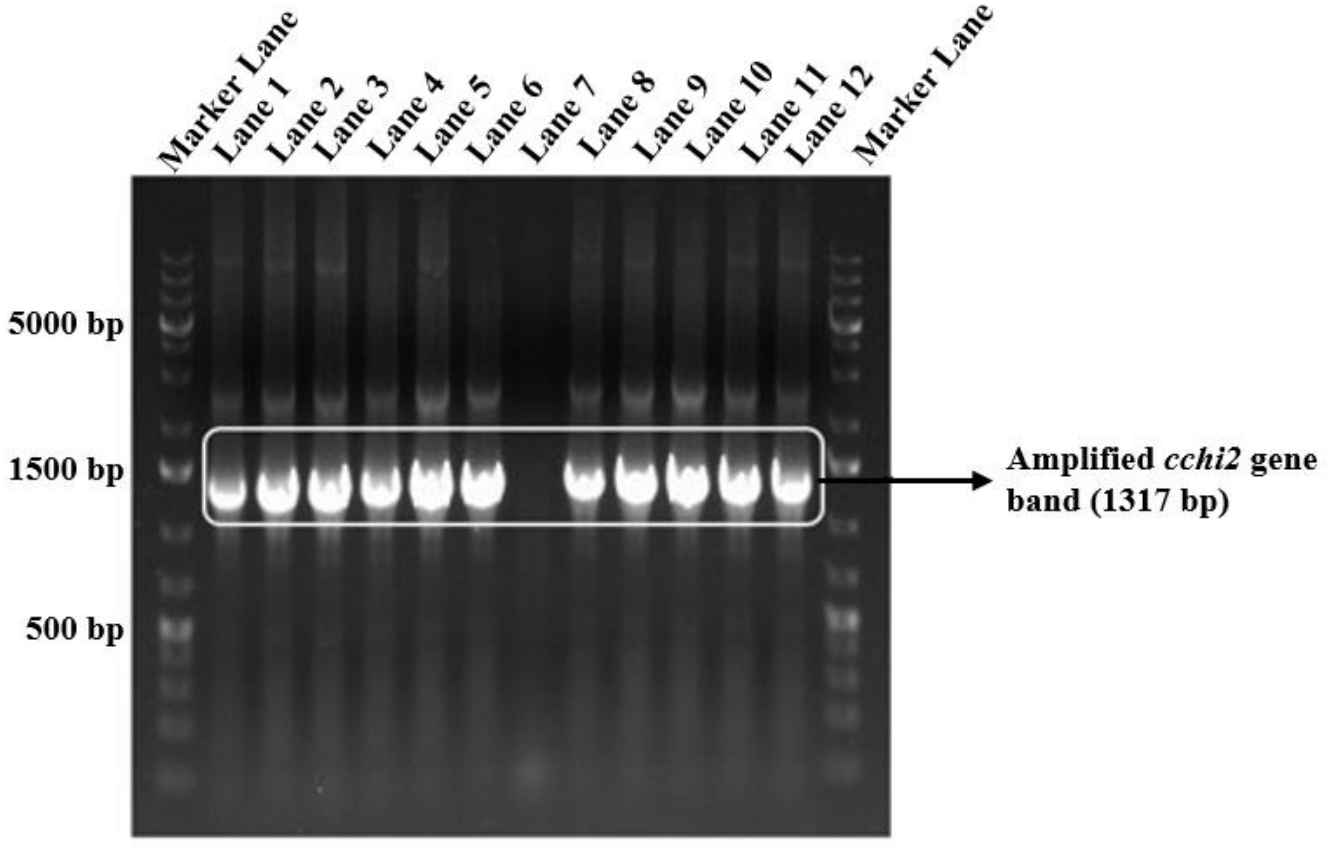
Agarose gel analysis showing PCR amplified *cchi2* gene (1317 bp) bands from *cchi2* clones. PCR confirmation for positive clones was done using Taq DNA polymerase and *cchi2* gene-specific primers, utilizing plasmid DNA isolated from *cchi2* clone’s 1st to 12th as templates. Marker lane – 1 Kb plus DNA Ladder (Thermo Scientific). Lane 1 to 6, 8 to 12 – Except the 7th plasmid all 11 plasmids are showing the *cchi2* gene (1317 bp) insert

### 3.4 Expression and affinity purification of wild-type Chi2 and chimeric cChi2 proteins

The recombinant constructs pET-28a-*chi2* and pET-28a-*cchi2* were transformed into competent cells of *E. coli* BL21(DE3). The selected transformants were cultured in LB medium containing 50 µg/mL kanamycin at 37°C. Protein expression was induced with 0.5 mM IPTG in mid-exponential growth phase and the cultures were grown at 16°C for 16 h. NDSB-301 (0.5 M) was added to the lysis buffer to facilitate solubilization of the recombinant proteins. Following cell lysis, both Chi2 and cChi2 proteins were recovered in the soluble fraction of the lysate and purified using Ni–NTA affinity chromatography. The apparent molecular masses of purified Chi2 and cChi2 were 42.76 kDa and 45.04 kDa, respectively. Various fractions, including the purified proteins eluted from the column, were analyzed on 12% SDS-PAGE (Fig. 10). The gels were imaged using Bio-Rad Gel Doc EZ system and analyzed using the image Lab 4.0 software.

**Fig. 10.**
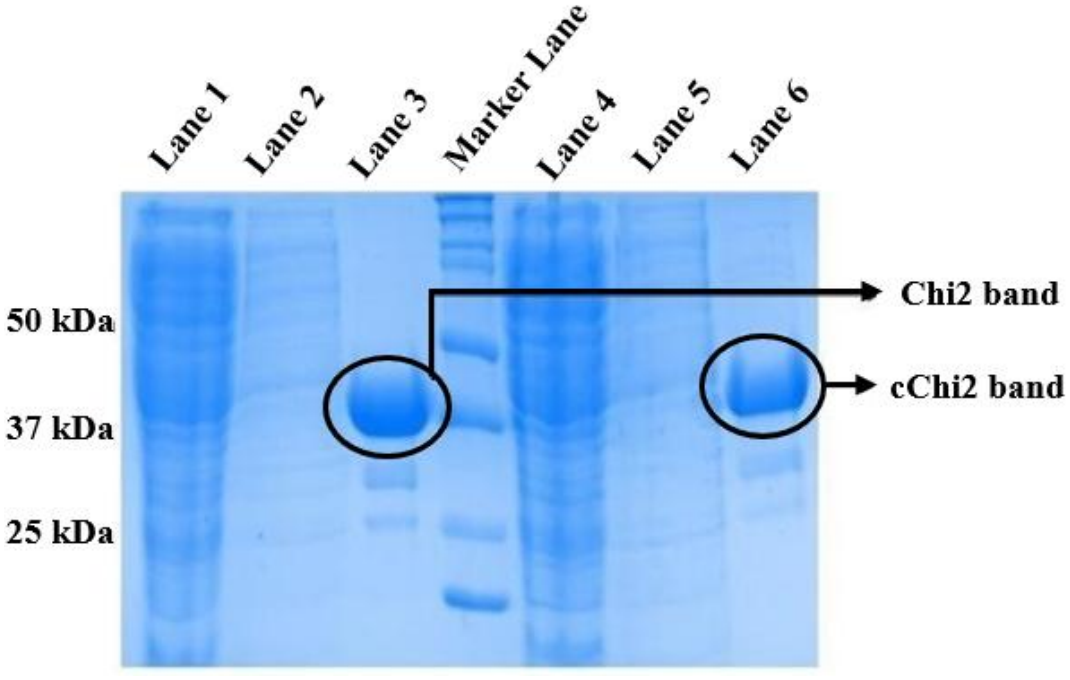
Purification profile of recombinant Chi2-(His)_6_ and cChi2-(His)_6_ proteins on 12% (w/v) polyacrylamide gel. SDS-PAGE was used to resolve the proteins and Coomassie Brilliant Blue was used to stain them. Marker Lane: Precision Plus protein ladder, (Biorad 1610374), lane 1: cell pellet after sonication, lane 1: flow-through (Chi2), lane 2: last column wash (Chi2), lane 3: purified Chi2 protein (42.76 kDa) cell-free medium supernatant after sonication, lane 4: flow-through (cChi2) lane 5: last column wash (cChi2), lane 6: purified cChi2 protein (45.04 kDa).

### 3.5 Comparative binding assay

To assess whether chitin-binding domain (ChBD) swapping could improve cuticle binding, the native ChBD of Chi2 from *Metarhizium anisopliae* was replaced by the ChBD from *Bombyx mori* to generate the chimeric chitinase cChi2. The comparative binding assays showed that cChi2 exhibited significanlty higher binding to powdered *Samia ricini* cuticle powder than wild-type Chi2. The amount of enzyme bound to the cuticle increased from 8.26 µg/mg of cuticle powder for Chi2 to 10.81 µg/mg for cChi2 (Fig. 11), representing a 30.87% (paired t-test, *p* = 0.041) increase in the binding efficiency of chimeric chitinase. These results are consistent with the hypothesis that the substitution of the native ChBD by the *Bombyx mori* ChBD increases the cuticle-binding potential of Chi2.

**Fig. 11.**
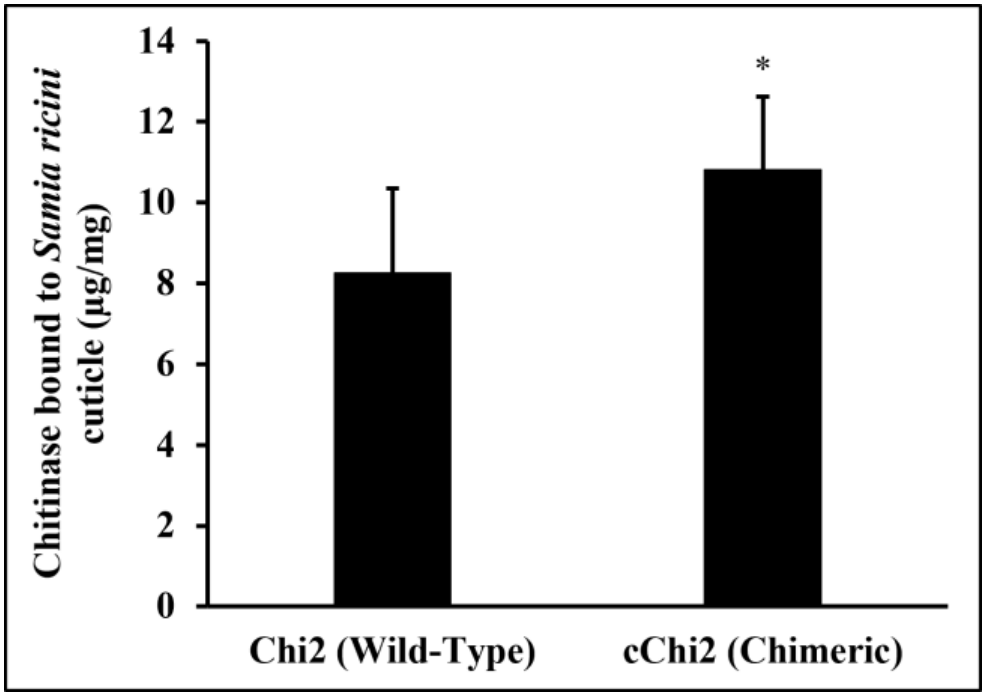
Cuticle binding analysis of wild-type Chi2 and chimeric cChi2 chitinase The percent protein bound was determined from assay mixtures containing 5 mg *Samia ricini’s* cuticle powder in 50 mM potassium phosphate buffer (pH 6.0) plus 100 μg chitinase. Chi2 - the amount of Chi2 protein bound (8.26 µg/mg) of the powdered cuticle. cChi2-the amount of cChi2 chimeric protein bound (10.81 µg/mg) of the powdered cuticle. *-The results of the paired t-test are statistically significant (*p* < 0.041) and represent the mean values from three independent experiments.

### 3.6 Comparative chitinase assay

To evaluate the effect of substitution of the chitin-binding domain (ChBD) of *Metarhizium anisopliae* Chi2 chitinase with the ChBD of *Bombyx mori*, the comparative chitinase assays were performed. The chitinase activity was measured using DNSA method by quantifying the release of reducing sugars from powdered cuticle of *Samia ricin*i. The specific activity of chimeric chitinase cChi2 (0.607 U/mg) was 48.05% higher than that of wild-type Chi2 (0.410 U/mg) (Fig. 12). However, this difference was not statistically significant (paired t-test*, p* = 0.109), and more experiments are needed to confirm whether the introduction of the native ChBD consistently increases catalytic activity toward insect cuticle.

**Fig. 12.**
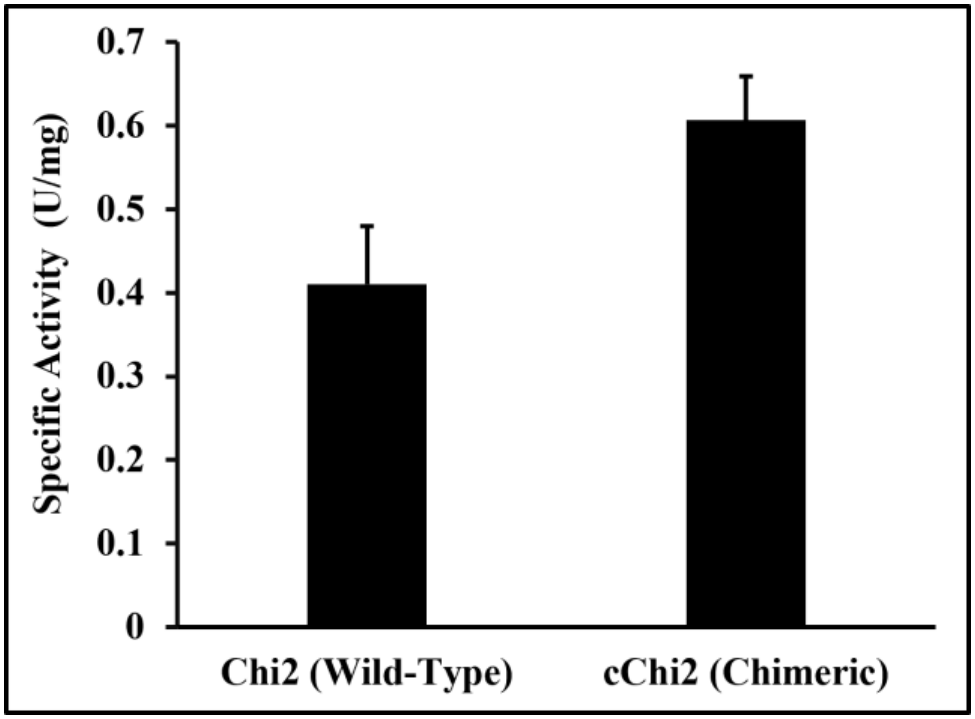
Comparative enzymatic analysis with wild-type Chi2 chitinase and chimeric cChi2 chitinase using *Samia ricini’s* cuticle powder as substrate. Chi2 – Specific activity of wild-type Chi2 enzyme (0.410 U/mg). cChi2 - Specific activity of chimeric cChi2 enzyme (0.607 U/mg). The chimeric chitinase cChi2 showed higher specific activity than the wild-type Chi2; however, the difference was not statistically significant (Paired t-test, *p* = 0.109).

### 3.7 Structural modeling and conserved domain analysis

The PHYRE2 web server was used to model the three-dimensional structures of *Metarhizium anisopliae’s* Chi2 chitinase and the *Bombyx mori* chitin-binding domain (BmChBD) proteins. For Chi2, PHYRE2 selected chitinase from *Hevea brasiliensis* (PDB ID: 2HVM) as the best-matching template, with 100% confidence and 77% sequence coverage (Fig. 13). BmChBD was modeled using avirulence protein 4 (Avr4) from *Cladosporium fulvum* as the template, with 99.4% confidence and 96% sequence coverage. Secondary-structure prediction by I-TASSER indicated that wild-type Chi2 comprised 67.33% random coils, 10.72% β-strands, and 21.95% α-helices, whereas chimeric cChi2 comprised 68.59% random coils, 11.81% β-strands, and 19.60% α-helices. The predicted structures of Chi2 and BmChBD were combined using UCSF Chimera to generate a three-dimensional model of cChi2 (Fig. 14).

**Fig. 13.**
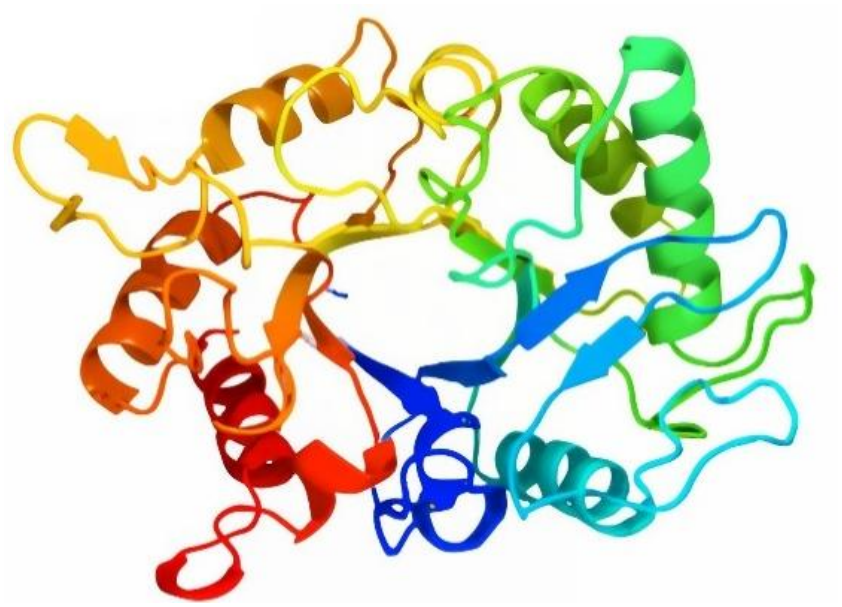
The 3D protein structure of wild-type Chi2 chitinase was modeled by the PHYRE2 web server. The predicted model attains a 100.00% confidence with 77% coverage and 36% identity to the template d2hvma (PDBe-2hvm) with a PDBe title of Hevamine a at 1.8-angstrom resolution

**Fig. 14.**
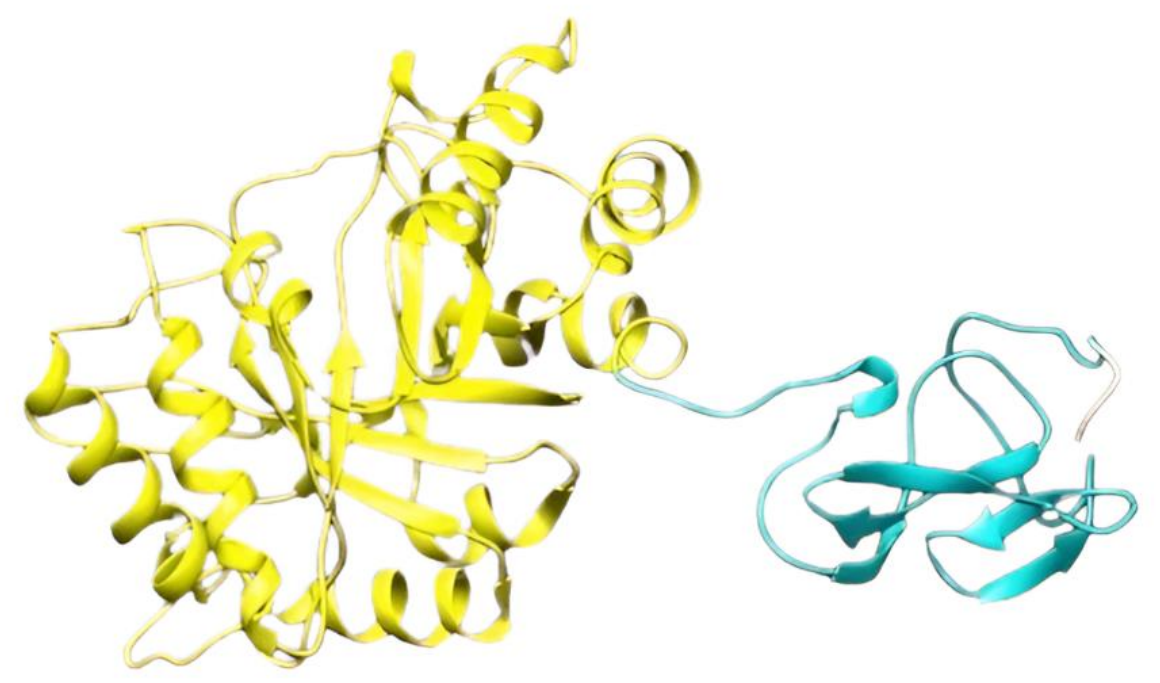
The structure of BmChBD was generated by the PHYRE2 web server. The predicted model attains a 99.4 % confidence with 96 % coverage and 35 % identity to the template c6bn0C (PDBe-6bn0) Avirulence protein 4 (Avr4) from *Cladosporium fulvum* bound to the hexasaccharide of chitin. The 3D protein structure of chimeric cChi2 was generated by merging the modeled structure of Chi2 and BmChBD using UCSF-Chimera software. Yellow part - Chi2 (without chitin-binding domain), Blue part – *Bombyx mori* chitin-binding domain.

Conserved domain analysis by NCBI Conserved Domain Search tool identified the the two major conserved regions: GH18 chitinase-like superfamily domain and the CBM1 (fungal cellulose-binding) domain. GH18 family chitinases hydrolyze chitin, a polymer of β-1,4-linked N-acetylglucosamine (GlcNAc), which is a major component of fungal cell walls and arthropod exoskeletons. The GH18 domain adopts an (β/α)8-barrel structure with a prominent active-site cleft at the C-terminus. Members of this family include plant chitinases (types III and V), endo-β-N-acetylglucosaminidases, hevamine, chitotriosidase, chitobiase, and chitolectins.

### 3.8 Sequence Similarity and phylogenetic analysis

The multiple sequence alignment was performed using Clustal Omega and the phylogenetic tree was constructed using MEGA 11 based on the alignment (Fig. 15). BLASTP was used to analyse the sequence similarity of the Chi2 protein of *Metarhizium anisopliae* with chitinases from other organisms. The Chi2 protein showed 82% sequence identity to chitinase-3 from *Pochonia chlamydosporia* strain 170, 73.79% to endochitinase-2 from *Tolypocladium ophioglossoides*, 81.96% to chitinase-2 from *Purpureocillium lilacinum*, and 79.44% to chitinase from *Cordyceps militaris* strain CM01. Chi2 also showed sequence identities of 64.09% with *Lachnellula suecica*, 68.51% with *Scytalidium lignicola*, 62.59% with *Xylaria nigripes*, 71.75% with *Daldinia childiae*, and 65.48% with *Hyaloscypha* sp. PMI 1271.

**Fig. 15.**
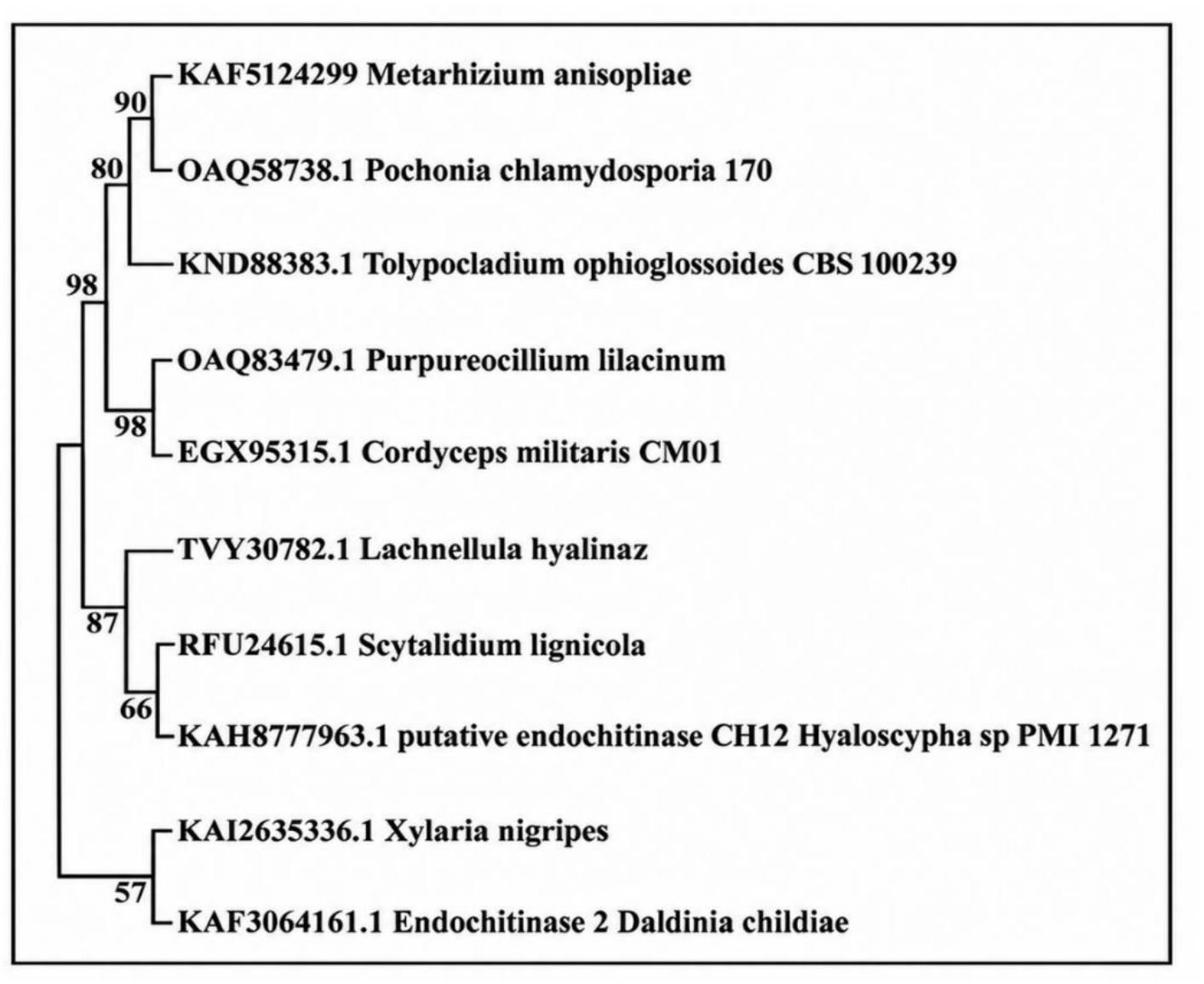
Phylogenetic tree depicting the evolutionary relationship of *Metarhizium anisopliae* Chi2 chitinase with chitinases from different organisms. The construction of this phylogenetic tree was carried out using the MEGA version 11 software, a robust and widely used tool for conducting evolutionary analysis and constructing phylogenetic trees. Neighbor-joining approach with the Poisson model for multiple amino acid substitution and 1000 random bootstrap repeats was used. High bootstrap values (close to 100%) indicate strong support for the branches. Alignment of all sequences was done using clustal omega. Binomen genus-species names are used. The evolutionary relationship revealed that *M. anisopliae’s* chitinase was most closely related to the chitinase-3 of *Pochonia chlamydosporia* 170.

### 3.9 Discussion

Chitin is a major structural component of arthropod exoskeletons (29), making chitinases promising biopesticide components for degrading insect cuticles (30, 31). During infection, entomopathogenic fungi such as *B. bassiana* and *M. anisopliae* breach the cuticle through lipases, chitinases and proteases (32, 33), and chitinases contribute substantially to their virulence. *B. bassiana* and *M. anisopliae* transformants overexpressing *Bbchit1* (34) and *chi2* (17) genes, respectively, showed considerably lower LT_50_ than wild-type strains. Because chitinases must bind and degrade insoluble chitin within the cuticle, engineering their chitin-binding domain (ChBD) is an attractive strategy to improve their performance.

In this study, replacing the native ChBD (CBM1 family) of *M. anisopliae* Chi2 with BmChBD (CBM14 family) increased binding to powdered *S. ricini* cuticle by 31% (*p* = 0.041; n = 3), whereas specific chitinase activity showed only a non-significant trend toward higher activity (*p* = 0.109; n = 3). To our knowledge, this is the first report describing the replacement of the native chitin-binding domain of *M. anisopliae* Chi2 with a *B. mori*-derived ChBD. Earlier studies instead added ChBDs to chitinases that naturally lack one, either in *B. bassiana* (26) or by heterologous expression of *M. anisopliae chit42* hybrids in *Trichoderma koningii* (35).

The increased cuticle binding of cChi2 is consistent with earlier ChBD engineering studies that improved binding or activity. Exchanging ChBDs between *Bacillus thuringiensis* and *Bacillus licheniformis* chitinases increased affinity toward chitinous substrates (25), replacing the ChBD of *Streptomyces albolongus* SaChiA4 with that of *Bacillus circulans* ChiA1 increased activity toward chitin powder by about 54% (23), and the chimeric chitinase ChC showed 70% higher insoluble-chitin binding (36). Conversely, deleting the ChBD from *B. circulans* chitinase A1 markedly reduced binding to and hydrolysis of insoluble chitin (37). These findings support the view that ChBDs are modular determinants of enzyme–substrate association that can be exchanged to tune binding. An insect-derived domain may be particularly suitable for this purpose, because CBM14 domains such as BmChBD are naturally associated with chitin-rich insect structures (27, 28), and insect chitinases act on cuticular chitin during molting (38). Insect-derived ChBDs have also been used successfully in hybrid enzymes (39). Importantly, the increased binding was observed using *S. ricini* cuticle powder, an insect-derived chitin-containing substrate relevant to the natural infection process, and is likely mediated by BmChBD–cuticular chitin interaction (26, 27).

ChBDs act mainly by increasing enzyme-substrate proximity on insoluble substrates (21–24), so the enhanced cuticle binding of cChi2 was expected to raise its chitinolytic activity on the same substrate. Specific activity showed a non-significant trend toward an increase relative to wild-type Chi2, in the direction expected from the binding result (*p* = 0.109). With n = 3, the study may have lacked power to detect a modest difference, so this result is inconclusive rather than evidence of no effect. Larger replicate numbers and kinetic analysis (K_m_, k_cat_) will be needed to determine whether improved binding translates into higher cuticle-degrading activity.

Fan et al. (26) fused BmChBD to the ChBD-lacking chitinase *Bbchit1* and observed higher chitin binding and chitinolytic activity, along with a 23% lower LT_50_ of *B. bassiana* against *Myzus persicae*. In that case, BmChBD was added to an enzyme with no binding module, whereas in cChi2 it replaced an existing ChBD. Our results are broadly consistent with theirs: cChi2 showed increased cuticle binding, but its specific activity showed only a non-significant upward trend. These findings suggest that an insect-derived ChBD may improve the substrate interaction of a fungal chitinase, whether added or swapped in. Whether this translates into improved cuticle penetration and virulence remains to be tested in bioassays.

The in-silico analyses provide only limited context for these observations. Conserved domain analysis confirmed the GH18 catalytic domain and CBM1 family of the native ChBD of Chi2. A preliminary cChi2 model was generated using PHYRE2 (40) and assembled in UCSF Chimera (41). The four C-terminal residues of the native ChBD were retained downstream of BmChBD, which may have helped maintain structural integrity and proper folding of the chimeric protein. I-TASSER (42) secondary-structure predictions showed only minor differences between Chi2 (α helix 21.95 % β strands 10.72 % random coils 67.33 %) and cChi2 (α helix 19.6 % β strands 11.81 % random coils 68.59 %), suggesting that the domain substitution had little effect on the predicted secondary-structure composition. However, the model is predictive and was not experimentally validated. Structural and biophysical studies will be needed to explain the mechanism behind the increased cuticle binding.

This study has some limitations. The sample size was small (n = 3). Binding and activity were assessed on powdered cuticle of *S. ricini* under in-vitro conditions, not *in vivo*. Both enzymes were expressed in *E. coli* BL21(DE3), which allows a direct comparison between Chi2 and cChi2 but lacks eukaryotic post-translational modifications such as glycosylation; their effect on the activity of native fungal enzymes was not examined. We did not measure kinetic parameters, enzyme stability, or fungal virulence, so we cannot say whether the increased binding would translate into faster cuticle degradation or a shorter time to kill *in vivo*.

In summary, replacing Chi2’s native CBM1 with the insect-derived BmChBD significantly enhanced binding to *S. ricini’s* cuticle powder in vitro, although specific activity showed only a non-significant trend toward higher activity. These results indicate that substituting ChBDs may improve the cuticle-binding efficiency of fungal chitinases. Future studies should characterize the chimeric enzyme kinetically and structurally and verify the observed activity trend with a larger number of replicates. To assess cChi2’s effects on cuticle penetration and virulence, it should be expressed in *M. anisopliae* and evaluated in bioassays.

## Supporting information

Supplementary Data: Tables and DNA Sequences

