## Supplementary Data: Tables and DNA Sequences for "Replacing the Native Chitin-Binding Domain of *Metarhizium anisopliae* Chi2 Chitinase with a *Bombyx mori*-Derived Domain Enhances Insect Cuticle Binding of the Chimeric Enzyme cChi2 In Vitro"


**Table S1: Composition of the laboratory-prepared Gibson Assembly Master Mix**

| Component | Volume (µl) |
| --- | --- |
| 5× Isothermal Mix | 30.8 |
| T5 Exonuclease (10 U/µl) | 0.4 |
| Phusion High-Fidelity DNA Polymerase (2 U/µl) | 1.2 |
| Taq DNA Ligase (40 U/µl) | 1.6 |
| Nuclease-free water | 86.0 |
| Total volume | 120.0 |

**Table S2: Primer sequences used for amplification of *chi2* gene and *chi2Bm* fragment from *Metarhizium anisopliae* and *Bmchi2* fragment from *Bombyx mori***

| Primer | Sequence |
| --- | --- |
| ***chi2 Exon I FP_ NcoI_pET28a_Over hang*** | **5’- CTTTAAGAAGGAGATATACCATGGTGCCCTTGACTGACAAGATATCAGTCAAGCC – 3’** |
| ***chi2 Exon I RP_chi2 Exon II_overhang*** | **5’- GACGTGCTGATGTAGCATGATTGGCCTATAGTGCCTGAAGGTATGTTGC – 3** |
| ***chi2 Exon II FP_ chi2 Exon I_overhang*** | **5’- GGCAACATACCTTCAGGCACTATAG GCCAATCATGCTACATCAGCAC – 3’** |
| ***chi2 Exon II RP_chi2 Exon III_overhang*** | **5’– GACCGGAATAGCCCTCGCCGCCGCACTGACCCCACTGGGGAAC – 3’** |
| ***chi2 Exon III FP_chi2 Exon II overhang*** | **5’ – CGGCACTGTTCCCCAGTGGGGTCAGTGCGGCGGCGAGGGCTAT – 3’** |
| ***chi2 Exon III RP_His Tag_XhoI_pET28a_Overhang*** | **5’– GGTGGTGGTGGTGCTCGAGTTAATGATGATGATGATGATGCCGGCATGACGACCACCAA – 3’** |
| ***chi2Bm FP_ NcoI_pET28a_Over hang*** | 5’– **CTTTAAGAAGGAGATATACCATGGTGCCCTTGACTGACAAGATATCAG** –3’ |
| ***Chi2bm RP_BmChBD_overhang*** | 5’ - **GTCCTCAGAGTTACACACATC GGGAACAGTGCCGCCG** – 3’ |
| ***Bmchi2*** | 5’ – **CCGGCGGCACTGTTCCC GATGTGTGTAACTCTGAGG** – 3’ |

| | |
| --- | --- |
| ***FP_chi2_overhang*** | |
| ***Bmchi2 _RP_His Tag_XhoI_pET28a_Overhang*** | 5’ – **GGTGGTGGTGGTGCTCGAGTTAATGATGATGATGATGATG**<br>**CCGGCATGACGA AGGCCAATCGCAAACGTTAAG** – 3’ |

**Table S3: Components of PCR mixture for amplification of Chi2 exon I, II, and III from the genomic DNA of *Metarhizium anisopliae.***

| PCR components | Volume (µl) | Final concentration |
| --- | --- | --- |
| Nuclease-free water | 30.0 | -- |
| 5x reaction buffer | 10.0 | 1x |
| dNTP mix (10 mM) | 1.0 | 0.2 mM |
| Forward primer (10 µM) | 2.5 | 0.5 µM |
| Reverse primer (10 µM) | 2.5 | 0.5 µM |
| DMSO | 1.5 | 3% |
| Template (Genomic DNA 50 µg/mL) | 2.0 | 100.0 ng |
| Phusion DNA polymerase (2 U/µl) | 0.5 | 0.02 U/µl |
| Total | 50.0 | -- |

**Table S4: PCR cycles conditions for amplification of Chi2 Exon-I from *Metarhizium anisopliae***

| Steps | PCR Conditions | Time |
| --- | --- | --- |
| | | 2 min |
| I. Denaturation at 98°C | | |
| II. 30 cycles of | i) Denaturation at 98°C | 10 s |
| | ii) Annealing at 64°C | 30 s |
| | iii) Extension at 72°C | 15 s |
| III. Final extension at 72°C | | 10 min |

**Table S5: PCR cycles conditions for amplification of Chi2 Exon-II from *Metarhizium anisopliae***

| Steps | PCR Conditions | Time |
| --- | --- | --- |
| | | 2 min |
| I. Denaturation at 98°C | | |
| II. 30 cycles of | i) Denaturation at 98°C | 10 s |
| | ii) Annealing at 66°C | 30 s |

| | | |
|---|---|---|
| | iii) Extension at 72°C | 30 s |
| III. Final extension at 72°C | | 10 min |

**Table S6: PCR cycles conditions for amplification of Chi2 Exon-III from *Metarhizium anisopliae***

| Steps | PCR Conditions | Time |
|---|---|---|
| | | 2 min |
| I. Denaturation at 98°C | | |
| II. 30 cycles of | i) Denaturation at 98°C | 10 s |
| | ii) Annealing at 70 °C | 30 s |
| | iii) Extension at 72°C | 15 s |
| III. Final extension at 72°C | | 10 min |

**Table S7: Components of PCR mixture for amplification of Full Chi2 gene of *Metarhizium anisopliae.***

| PCR components | Volume (µl) | Final concentration |
|---|---|---|
| Nuclease-free water | 30.0 | -- |
| 5x reaction buffer | 10.0 | 1x |
| dNTP mix (10 mM) | 1.0 | 0.2 mM |
| Forward primer (10 µM) | 2.5 | 0.5 µM |
| Reverse primer (10 µM) | 2.5 | 0.5 µM |
| DMSO | 1.5 | 3% |
| cDNA (30.0 µg/mL)<br>Total 50.0 -- | 2.0 | 60.0 ng |
| Phusion DNA polymerase (2 U/µl) | 0.5 | 0.02 U/µl |
| Total | 50.0 | -- |

**Table S8: PCR cycles conditions for amplification of full Chi2 gene from *Metarhizium anisopliae***

| Steps | PCR Conditions | Time |
|---|---|---|
| | | 2 min |
| I. Denaturation at 98°C | | |
| II. 30 cycles of | i) Denaturation at 98°C | 10 s |
| | ii) Annealing at 70°C | 30 s |
| | iii) Extension at 72°C | 40 s |

| | | |
| --- | --- | --- |
| III. Final extension at 72°C | | 10 min |

**Table S9: Components of PCR mixture for amplification of *Bmchi2***

| PCR components | Volume (µl) | Final concentration |
| --- | --- | --- |
| Nuclease-free water | 30.0 | -- |
| 5x reaction buffer | 10.0 | 1x |
| dNTP mix (10 mM) | 1.0 | 0.2 mM |
| Forward primer (10 µM) | 2.5 | 0.5 µM |
| Reverse primer (10 µM) | 2.5 | 0.5 µM |
| DMSO | 1.5 | 3% |
| Template (Genomic DNA 50 µg/mL) | 2.0 | 90.0 ng |
| Phusion DNA polymerase (2 U/µl) | 0.5 | 0.02 U/µl |
| Total | 50.0 | -- |

**Table S10: PCR cycles conditions for amplification of *Bmchi2* fragment**

| Steps | PCR Conditions | Time |
| --- | --- | --- |
| | | 2 min |
| I. Denaturation at 98°C | | |
| II. 30 cycles of | i) Denaturation at 98°C | 10 s |
| | ii) Annealing at 70°C | 30 s |
| | iii) Extension at 72°C | 15 s |
| III. Final extension at 72°C | | 10 min |

**Table S11: Components of PCR mixture for amplification of *Chi2Bm***

| PCR components | Volume (µl) | Final concentration |
| --- | --- | --- |
| Nuclease-free water | 42.8 | -- |
| 5x reaction buffer | 14.0 | 1x |
| dNTP mix (10 mM) | 1.4 | 0.2 mM |
| Forward primer (10 µM) | 3.5 | 0.5 µM |
| Reverse primer (10 µM) | 3.5 | 0.5 µM |
| DMSO | 2.1 | 3% |

| | | |
|---|---|---|
| Template (chi2 cDNA 50.0 µg/mL) | 2.0 | 100.0 ng |
| Phusion DNA polymerase (2 U/µl) | 0.7 | 0.02 U/µl |
| Total | 70.0 | -- |

### Table S12: PCR cycles conditions for amplification of *Chi2bm* fragment

| Steps | PCR Conditions | Time |
|---|---|---|
| | | 2 min |
| I. Denaturation at 98°C | | |
| II. 30 cycles of | i) Denaturation at 98°C | 10 s |
| | ii) Annealing at 60°C | 30 s |
| | iii) Extension at 72°C | 15 s |
| III. Final extension at 72°C | | 10 min |

### Table S13: Composition of restriction digestion reaction for *Chi2* and *cChi2* plasmids

| Components | Volume (µl) |
|---|---|
| 10x cut smart buffer | 2.0 |
| Nuclease-free water | 7.0 |
| Plasmid DNA (40 ng/µl) | 10.0 |
| NcoI (20 U/µl) | 0.5 |
| XhoI (20 U/µl) | 0.5 |
| Total | 20.0 |

### Table S14: Secondary structure analysis of Chi2 and cChi2 proteins

| Protein | α helix | β strands | Random coils |
|---|---|---|---|
| **Chi2** | 21.95 % | 10.72 % | 67.33 % |
| **cChi2** | 19.6 % | 11.81 % | 68.59 % |

ATGCATCATCTACGCGCTCTCGTCGGCGTCGGCCTTGCTGGTCTGGCGGCCGGGGTGCCCTTGACTGACAAGATATCAGTCAAGCCACGA
CAAGCACCCGGAGCGCAAAATGTCGTCTACTGGGGGCAGAACGGCGGCGGTACGATCGAAAATAACGACCTCGCGGCGTATTGCCAGCCC
AATTCCGGAATCGACGTTTTGGTTCTTGCATTTCTGTATCAATTTGGAAATGGCGGCAACATACCTTCAGGCACTATAGGCCAATCATGC
TACATCAGCACGTCCGGCCAGGGTCAAAACTGCGAAGCCCTCACCGCAGCCATACACACCTGCCAGTCCGCCGGTGTCAAGATCGTCCTG
TCCCTCGGCGGCGCGACGAGCTCCTACTCCCTCCAGACGCAGGCGCAAGCCGAGCAAATAGGCCAGTACCTATGGGACTCGTACGGCAAC

TCTGGAAACAAGACGGTGCAGCGGCCGTTTGGCAGCAACTTTGTCAACGGGTTCGACTTCGACATTGAAGTCAACGGCGGCAGCAGCCAG
TACTACCAGTACATGATTGCCAAGCTGCGCGCCAACTTTGCGTCGGACAAGTCCAACACGTACCTGATTACCGGCGCGCCGCAGTGCCCC
ATCCCCGAGCCCAACATGGGCGTCATCATCAGCAACTCCGTCTTTGACCATCTCTACGTCCAGTTCTACAATAATAACAACTACACGGTC
CCCTGCGCGCTGGGCATCAACGGCAACGCCCCCTTCAACTACAACAACTGGACCTCCTTTATCGCCGACACGCCGTCGGCCGGTGCCAAG
ATCTTCATTGGCGTGCCGGCCTCGCCGCTCGCGTCGACGGGGACGCCCAGCGGCGCGCAGTACTACGCCGCGCCGGAGCAACTGGCCGCC
ATTGTCGGCGAGTACAGGAGCGACGCCCATTTCGGCGGCATCATGATGTGGAGCGCGGGATTTTCGGATGCCAATGTCAACGACGGGTGC
ACGTATGCGCAGCAGGCAAAGAGTATCCTCGTCAACGGGGCGCCTTGCCCATCGTCGGGGCCTCCGAGTTCTACGCCGGCAACAGCCCCG
GCCCCGACCGCGACCACGATGCCATCTTCGACTTCGGTGTCCTCTCCGACAGCGTCGCCTACCGGCGGCACTGTTCCCCAGTGGGGTCAG
TGCGGCGGCGAGGGCTATTCCGGTTCTACCCAGTGCGTTCCCCCTTACCAATGTGTCAAGCAAGGCGATTGGTGGTCGTCATGCCGGTGA

**Supplementary Figure S1: *chi2* DNA sequence retrieved from NCBI (accession no. DQ011663.2)**

CTTTAAGAAGGAGATATACCATGGTGCCCTTGACTGACAAGATATCAGTCAAGCC**G**CGACAAGCACCCGGAGCGCAAA
A**C**GTCGTCTA**T**TGGGGGCAGAA**T**GGCGGCGGTACGATCGA**G**AATAACGACCTCGCGGCGTATTGCCA**A**CCCAATTCCGG
AATCGACGTTTTGGTTCTTGCATTTCTGTATCAATTTGGAAATGGCGGCAACATACCTTCAGGCACTATAGGCCAATCAT
GCTACATCAGCACGTCCGGCCAGGGTCAAAACTGCGAAGCCCT**G**ACCGCAGCCATACACACCTGCCAGTCCGCCGGTGT
CAAGATC**A**TCCTGTCCCTCGGCGGCGCGACGAGCTCCTACTCCCTCCAGACGCAGGCGCA**G**GCCGAGCAAATAGGCCAG
TACCTATGGGA**T**TC**A**TACGGCAACTCTGGAAACAAGACGGTGCAGCGGCCGTTTGGCA**A**CAACTTTGTCAACGG**A**TTCG
ACTTCGACATTGAAGTCAACGGCGGCAGCAGCCAGTACTACCAGTACATGATTGCCAAGCT**A**CGC**T**CCAACTTTGCG**A**C
GGACAAGTCCAACACGTACCTGATTACCGGCGCGCCGCAGTGCCCCATCCCCGAGCCCAACATGGGCGTCATCATCAGC
AACTCCGTCTT**C**GACCATCTCTACGTCCAGTTCTACAA**C**AA**C**AACAACTACACGGTCCCCTGCGCGCTGGGCATCAACG
GCAACGCCCCCTTCAACTACAACAACTGGAC**G**TCCTTTATCGCCGA**T**ACGCCGTCGGCCGGTGCCAAGATCTTCATTGGC
GTGCCGGCCTCGCCGCT**G**GCGTCGACGGGGACGCCCAGCGGCGCGCAGTACTACGCCGCGCCGGAG**G**AACTGGCCGCC
ATTGTCGGCGA**A**TACAGGAGCGACGCCCATTTCGGCGGCATCATGATGTGGAGCGCGGG**C**TT**C**TCGGATGCCAATGTCA
ACGACGGGTGCACGTATGCGCAGCAGGCAAAGAGTATCCTCGTCAA**T**GG**A**GCGCCTTGC**G**CATCGTCGGGGCCTCCGAG
TTCTACGCCGGCAACAGC**T**CCGGCCCCGACCGCGACCACGATGCCATCTT**T**GAC**C**TC**CTC**TCC**AG**CAGCGTCGCCTACC
GGCGGCACTGTTCCCCAGTGGGGTCAGTGCGGCGGCGAGGGCTATTCCGGT**T**CTACCCAGTGCGTTCCCCCTTACCAATG
TGTCAAGCAAGGCGATTGGTGGTCGTCATGCCGGCATCATCATCATCATCATTAACTCGAGCACCACCACCACC

**Supplementary Figure S2: Actual sequence of *chi2* wild type (*Metarhizium anisopliae* 892) deduced by sequencing results, 1260 bp including vector overhangs**

***cchi2* (*chi2*-BmChBD), chimeric chitinase, 1317 bp including vector overhangs**

CTTTAAGAAGGAGATATACCATGGTGCCCTTGACTGACAAGATATCAGTCAAGCC**G**CGACAAGCACCCGGAGCGCAAA
A**C**GTCGTCTA**T**TGGGGGCAGAA**T**GGCGGCGGTACGATCGA**G**AATAACGACCTCGCGGCGTATTGCCA**A**CCCAATTCCGG
AATCGACGTTTTGGTTCTTGCATTTCTGTATCAATTTGGAAATGGCGGCAACATACCTTCAGGCACTATAGGCCAATCAT
GCTACATCAGCACGTCCGGCCAGGGTCAAAACTGCGAAGCCCT**G**ACCGCAGCCATACACACCTGCCAGTCCGCCGGTGT
CAAGATC**A**TCCTGTCCCTCGGCGGCGCGACGAGCTCCTACTCCCTCCAGACGCAGGCGCA**G**GCCGAGCAAATAGGCCAG
TACCTATGGGA**T**TC**A**TACGGCAACTCTGGAAACAAGACGGTGCAGCGGCCGTTTGGCA**A**CAACTTTGTCAACGG**A**TTCG
ACTTCGACATTGAAGTCAACGGCGGCAGCAGCCAGTACTACCAGTACATGATTGCCAAGCT**A**CGC**T**CCAACTTTGCG**A**C
GGACAAGTCCAACACGTACCTGATTACCGGCGCGCCGCAGTGCCCCATCCCCGAGCCCAACATGGGCGTCATCATCAGC
AACTCCGTCTT**C**GACCATCTCTACGTCCAGTTCTACAA**C**AA**C**AACAACTACACGGTCCCCTGCGCGCTGGGCATCAACG
GCAACGCCCCCTTCAACTACAACAACTGGAC**G**TCCTTTATCGCCGA**T**ACGCCGTCGGCCGGTGCCAAGATCTTCATTGGC
GTGCCGGCCTCGCCGCT**G**GCGTCGACGGGGACGCCCAGCGGCGCGCAGTACTACGCCGCGCCGGAG**G**AACTGGCCGCC
ATTGTCGGCGA**A**TACAGGAGCGACGCCCATTTCGGCGGCATCATGATGTGGAGCGCGGG**C**TT**C**TCGGATGCCAATGTCA
ACGACGGGTGCACGTATGCGCAGCAGGCAAAGAGTATCCTCGTCAA**T**GG**A**GCGCCTTGC**G**CATCGTCGGGGCCTCCGAG
TTCTACGCCGGCAACAGC**T**CCGGCCCCGACCGCGACCACGATGCCATCTT**T**GAC**C**TC**CTC**TCC**AG**CAGCGTCGCCTACC
GGCGGCACTGTTCCCGATGTGTGTAACTCTGAGGACGACTACGTACCAGACAAGAAAGAGTGTAGCAAGTATTGGCGAT
GTGTGAACGGCGAGGGAGTTCAATTCTCGTGTCAACCGGGGACAATCTTCAACGTGAAACTTAACGTTTGCGATTGGCC
TTCGTCATGCCGGCATCATCATCATCATCATTAACTCGAGCACCACCACCACC

**Total gene size – FP – 23 bp + gene 1242 bp + RP 52 bp = 1317 bp**

**Supplementary Figure S3: *chi2* DNA sequence (Genbank accession no. - PZ777553)**
